# Mechanical Homeostasis of Cortex Deformability – The Role of Actin and Myosin II Isoforms

**DOI:** 10.64898/2026.12.08.772171

**Authors:** Niklas Klatt, Paul Wecken, Shrabona Mukherjee, Marine Maupérin, Tabea Oswald, Sandra Citi, Andreas Janshoff

## Abstract

An emerging question is how the molecular composition of the apical cortex of polarized epithelial cells affects its mechanics. Epithelial cells express two cytoplasmic actin isoforms, β- and γ-actin, and the non-muscle myosin 2 isoforms NM2A and NM2B. Using atomic force microscopy and quantitative fluorescence analysis, we examined the apical cortex of MDCK II cells lacking or depleted of individual isoforms, with and without myosin inhibition or actin depolymerization. Loss of γ-actin softened the cortex despite the accumulation of NM2A and β-actin. Depletion of β-actin left stiffness unchanged while γ-actin and NM2A accumulated. Loss of NM2B reduced stiffness and tether-derived membrane tension, but did not alter contractile pre-stress, which depends on other myosin isoforms. In cells with reduced apical F-actin, myosin inhibition had little effect on pre-stress, whereas actin depolymerization still lowered it. Therefore, apical cortical mechanics depend on which isoforms make up the cortex rather than on their abundance, and compensatory changes do not necessarily restore mechanical homeostasis.

**Summary statement:** The apical cortex of epithelial cells is built from distinct actin and myosin 2 isoforms. Klatt et al. show that its mechanics depend on which isoforms are present, not their abundance, and that compensatory changes in composition do not necessarily restore mechanical homeostasis.

## Introduction

The apical actin cortex is the mechanical interface between an epithelium and its environment (Klingner et al., 2014). It is a thin, dynamically cross-linked actomyosin layer that sets cell shape, resists deformation, and generates the contractile tension transmitted through the apical junctional complex (Cartagena-Rivera et al., 2017; Clark et al., 2013; Brückner and Janshoff, 2018). Rather than being a homogeneous network, the cortex is built from specific cytoskeletal isoforms that dictate its mechanical properties. Epithelial cells co-express two cytoplasmic actin isoforms, β- and γ-actin, alongside the non-muscle myosin-2 motors NM2A and NM2B. MDCK II cells additionally express NM2C (Maupérin et al., 2025a), which was not perturbed in this study. Both the actin and the myosin isoforms have non-redundant functions at epithelial junctions (Ivanov et al., 2007, 2022; Smutny et al., 2010; Baranwal et al., 2012; Ebrahim et al., 2013). While β-actin preferentially forms thick, cable-like bundles, γ-actin assembles into stiffer, interlinked mesh-like networks enriched at the apical cortex (Dugina et al., 2009; Nietmann et al., 2023). Likewise, the myosin motors possess distinct kinetic signatures: NM2A cycles rapidly to generate active stress, whereas NM2B has a higher duty ratio and therefore remains bound to actin for a larger fraction of its ATPase cycle, acting primarily as a load-bearing, tension-maintaining crosslinker (Melli et al., 2018; Kovács et al., 2003; Wang et al., 2003; Norstrom et al., 2010; Nagy et al., 2013). Crucially, these components do not function in isolation but are wired into intricate biomechanical feedback circuits. Recent findings demonstrate that the loss of γ-actin triggers a compensatory upregulation and junctional accumulation of both NM2A and β-actin (Maupérin et al., 2025b). This specific shift in isoform composition increases tight junction membrane tortuosity but ultimately results in a softer apical membrane cortex. Conversely, NM2B operates within its own functional module to regulate apical cortical mechanics, ZO-1 stabilization, and cell size (Vasileva et al., 2022; Rouaud et al., 2023). The loss of NM2B reduces cortical stiffness and increases fluidity but does not perturb the overall pre-stress or tight junction tortuosity (Maupérin et al., 2025a). These distinct phenotypes suggest that pre-stress and elastic resistance are governed by different molecular subsets and their dynamic interactions.

The question which emerges is how the molecular composition of the cortex differentially affects the hallmarks of epithelial mechanics: pre-stress *T*_0_, stiffness 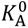 (area compressibility modulus), and energy dissipation *β* (fluidity). It is unclear to what extent the loss of one isoform is buffered by the redistribution of the others, and whether such compensation restores mechanical function or merely composition. Likewise, it remains unknown whether mechanical phenotypes arise from an altered abundance of individual components or from changes in molecular connectivity.

Here, we address these questions by combining atomic force microscopy (AFM) nanoindentation with quantitative fluorescence analysis of the apical cortex on the same cellular system. We measure the viscoelastic response of the central apical cortex of confluent Madin-Darby Canine Kidney type II (MDCK II) monolayers and extract pre-stress, area compressibility modulus (2D elastic stiffness) and energy dissipation (fluidity) for wild-type (WT) cells alongside a panel of genetic knockouts (γ-actin, NM2B) and transient knockdowns (β-actin, NM2A). Compared with earlier work (Maupérin et al., 2025b; a), this covers all four components with one method and adds acute perturbations, siRNA-mediated depletion of β-actin and NM2A, and membrane tension from tethers. This combined approach yields a consistent picture in which γ-actin acts as the stiff scaffold, NM2B contributes elastic resistance and dissipation without setting pre-stress, and NM2A, rather than β-actin, appears to carry the stiffness within the NM2A–β-actin circuit.

## Results

### γ-actin governs apical cortex mechanics

First, we used fluorescence microscopy to determine the amount of phalloidin-labeled F-actin, β-actin, NM2A, and NM2B in the apical cortex. Figure 1 A confirms the absence of γ-actin in the knockout clone used throughout this study (Maupérin et al., 2025b). In mixed cultures, KO cells showed no γ-actin signal (single arrow in Figure 1 A), whereas neighboring WT cells showed strong staining of apical γ-actin. The same KO cells, moreover, displayed increased β-actin labeling (double arrows in Figure 1 A).

**Figure 1.**
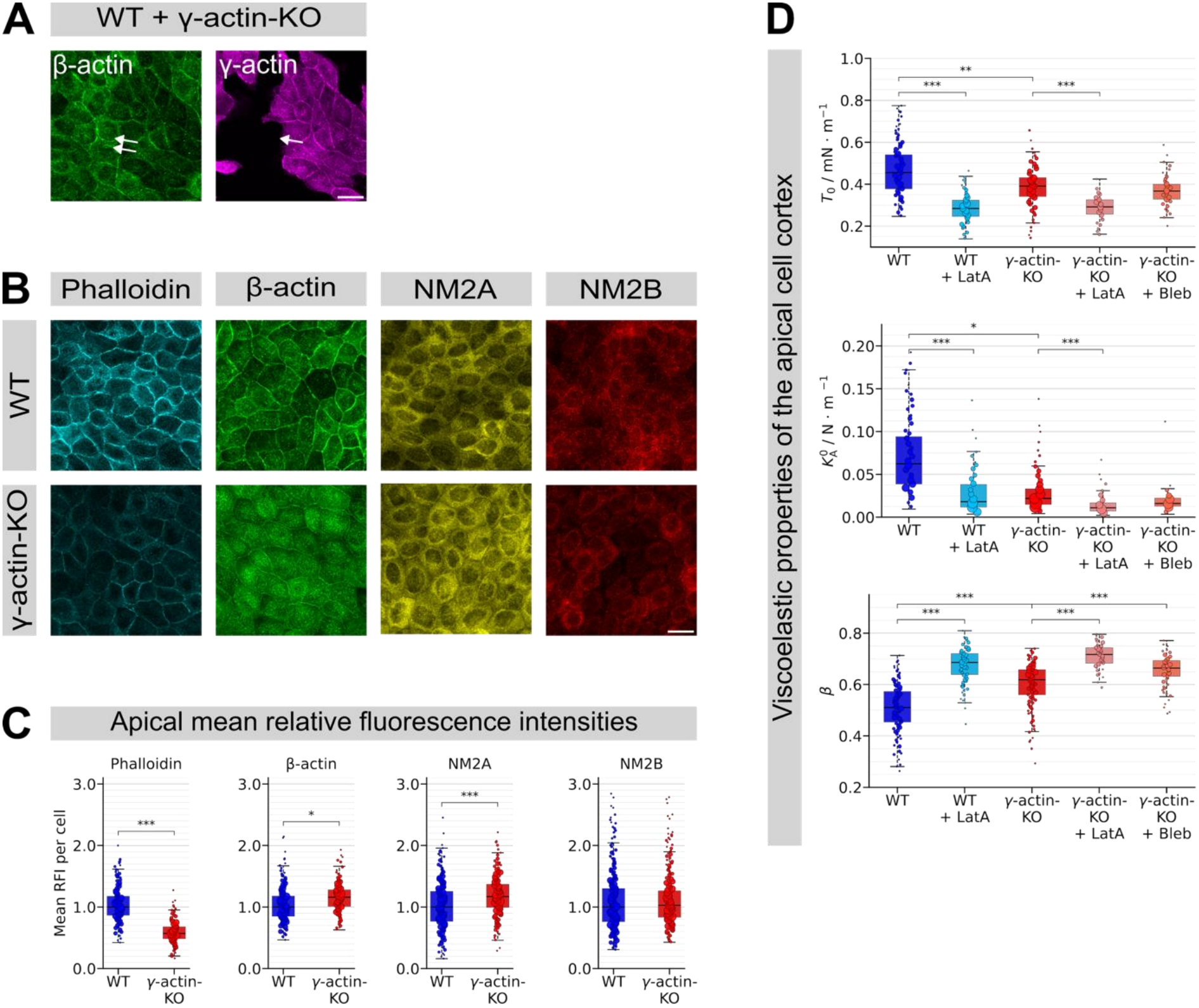
γ-actin is undetectable in γ-actin-KO MDCK II cells, which show increased apical NM2A and β-actin fluorescence intensity but reduced pre-stress *T*_0_ and cortical stiffness *K*_A_^0^ . **A** Representative confocal laser scanning microscopy (CLSM) apical sum intensity projections of a mixed culture of wild-type (WT) and γ-actin-knockout (γ-actin-KO) MDCK II cells, immunostained for β-actin (green) and γ-actin (magenta). γ-actin-KO cells lack any detectable γ-actin labeling and show increased β-actin labeling compared to neighboring WT cells. A single arrow indicates knockout of the targeted protein, and double arrows denote increased fluorescence labeling of the corresponding protein. B Exemplary CLSM apical sum intensity projections of WT and γ-actin-KO cells, immunostained for phalloidin-labeled F-actin (cyan), β-actin (green), non-muscle myosin 2A (NM2A, yellow), and non-muscle myosin 2B (NM2B, red). A, B Scale bars = 20 µm. C Quantification of apical mean relative fluorescence intensity (RFI) per cell for the four stainings shown in B, comparing WT (blue) and γ-actin-KO (red) cells. For each staining, values were normalized to the respective WT median. Apical mean RFI for phalloidin is reduced in γ-actin-KO cells (*p* < 0.0002, *N* = 2, *m* = 2; WT: *n* = 551, γ-actin-KO: *n* = 446), both NM2A and β-actin RFI are increased (NM2A: *p* < 0.0002, *N* = 3 *m* = 3, WT: *n* = 856, γ-actin-KO: *n* = 748; β-actin: *p* = 0.0108, *N* = 3, *m* = 4; WT: *n* = 676, γ-actin-KO: *n* = 511), while NM2B is unchanged (*p* = 0.8940, *N* = 3, *m* = 4, WT: *n* = 999, γ-actin-KO: *n* = 866). **D** Contractile pre-stress *T*_0_ (top), area compressibility modulus 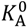 (center), and fluidity *β* (bottom) of the central apical cell cortex, measured by atomic force microscopy (AFM) nanoindentation, comparing WT (blue, *N* = 3, *m* = 7, *n* = 326), WT + latrunculin A (LatA) (light blue, *N* = 3, *m* = 6, *n* = 234), γ-actin-KO (red, *N* = 4, *m* = 8, *n* = 335), γ-actin-KO + LatA (salmon, *N* = 2, *m* = 4, *n* = 126) and γ-actin-KO + *para*-aminoblebbistatin (Bleb) (light coral, *N* = 2, *m* = 4, *n* = 138). γ-actin-KO cells show reduced pre-stress (*p* = 0.007) and stiffness 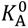 (*p* = 0.0300) alongside increased fluidity (*p* < 0.0002) relative to WT. LatA treatment reduces *T*_0_ and 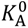 and increases *β* in both the WT (*p* < 0.0002 for all three parameters) and γ-actin-KO (*T*_0_, *β*: *p* < 0.0002, 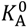: *p* = 0.0008) backgrounds. Bleb treatment does not significantly change *T*_0_ (*p* = 0.0714) or 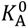 (*p* = 0.0604) but increases *β* (*p* < 0.0002) in γ-actin-KO cells. **C, D** Boxes show median and interquartile range, and whiskers extend to 1.5 times the interquartile range. Dots represent binned single-cell measurements, with marker area scaled to the number of cells per bin. Indicated significance levels were obtained from a hierarchical bootstrap test: *** *p* < 0.001, ** *p* < 0.01, * *p* < 0.05. Throughout, *N* = number of biological replicates, *m* = total number of technical replicates and *n* = total number of cells.

Sum intensity projections of the apical region were used to quantify the apical mean fluorescence intensity per cell, and values were normalized to the respective WT median to obtain the apical mean relative fluorescence intensity (RFI) (Figure 1 B, C). In γ-actin-KO cells, apical RFI was increased for NM2A and β-actin, whereas NM2B was unchanged. This matches the junctional pattern previously observed in mixed cultures of WT and γ-actin-KO cells, where both NM2A and β-actin accumulated at junctions while NM2B was unaffected (Maupérin et al., 2025b). Apical phalloidin RFI, however, was reduced in γ-actin-KO cells. In contrast, junctional phalloidin intensity was unchanged in mixed cultures of WT and γ-actin-KO cells and immunoblots of γ-actin-KO lysates showed unchanged total actin levels (Maupérin et al., 2025b). The loss of F-actin is therefore specific to the apical cortex of γ-actin-KO cells, indicating that the increase in apical β-actin levels does not compensate for the absence of γ-actin.

We then asked whether the observed alterations in RFI resulted from differences in cell size and plotted the apical mean RFI per cell against the corresponding cell area (Figure S1). Cells of both lines scattered similarly across the wide range of cell areas from 100 to 700 µm^2^, and although RFI decreased slightly with increasing cell area in all conditions, the change in RFI between WT and γ-actin-KO cells was significantly different among cells of comparable size, indicating that the shifts in apical RFI occur independently of cell size.

Next, we compared the apical mechanics of both cell lines by atomic force microscopy (AFM). The center of the apical cortex was indented at 2 µm s⁻¹ with a maximum force of 1 nN, corresponding to indentation depths of up to ∼1.5 µm in the softest cells. The indentation depth was then held constant and force relaxation over time was recorded (Figure S2 A, left; see Materials and Methods for details). Because the cortex is only a few hundred nanometers thick and rapidly renewing, its mechanical response is best captured by a tension-based shell model neglecting bending. AFM indentation-relaxation experiments on confluent monolayers yield three key parameters: the contractile pre-stress (*T*_0_), the area compressibility modulus (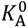) representing elastic resistance, and a power-law exponent (*β*) describing energy dissipation (Cordes et al., 2020; Hubrich et al., 2020; Nietmann et al., 2022). The model describes the measured force response from the contact point to the end of the relaxation segment (Figure S2 A, right).

γ-actin-KO cells showed reduced pre-stress *T*_0_ compared with WT (median ± SD: 0.39 ± 0.08 mN m^−1^ versus 0.46 ± 0.11 mN m^−1^), and a markedly reduced area compressibility modulus 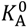 (0.022 ± 0.017 N m^−1^ versus 0.062 ± 0.040 N m^−1^), together with increased fluidity *β* (0.62 ± 0.08 versus 0.51 ± 0.09) (Figure 1 D). The apical cortex of γ-actin-KO cells is therefore less prestressed, considerably softer, and more fluid.

The reduced apical F-actin RFI raised the question of how much it contributes to the observed mechanical phenotype. To address this, we mimicked the loss of filamentous actin in both cell lines by treatment with latrunculin A (LatA), which binds monomeric actin in a 1:1 complex and accelerates the dissociation of subunits from filament ends, driving the net depolymerization of the actin cytoskeleton (Coué et al., 1987; Morton et al., 2000; Fujiwara et al., 2018). In confluent MDCK II monolayers this treatment has previously been shown to soften and fluidize the cortex (Brückner et al., 2019). LatA reduced *T*_0_ and 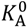, while increasing *β*, in WT cells as well as in γ-actin-KO cells. The two cell lines reached comparable values for *T*_0_ (0.28 ± 0.06 mN m^−1^ and 0.29 ± 0.06 mN m^−1^) and *β* (0.69 ± 0.06 and 0.72 ± 0.04) and similarly low values for 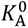 (0.018 ± 0.020 N m^−1^ and 0.011 ± 0.010 N m^−1^) (Figure 1 D).

Comparing the knockout to the LatA-treated WT cells helps to assess the contribution of γ-actin to the mechanical response. The loss of γ-actin by itself amounts to roughly 90% of the decrease in 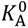 observed upon depolymerization, yet only about 40% of the decrease in *T*_0_ and 60% of the increase in *β*. The same treatment may drive the actin cortex of KO cells further toward depolymerization than that of WT cells, given their already reduced apical F-actin content (phalloidin RFI). The elastic resistance of the apical cortex relies largely on the presence of γ-actin, whereas a substantial part of its pre-stress persists after γ-actin loss, carried by the remaining cortical network, its coupling to the plasma membrane, and NM2 motor activity.

The increased apical NM2A RFI in γ-actin-KO cells may partially compensate for the loss of γ-actin by sustaining some of the pre-stress and stiffness remaining in the knockout cortex. We non-specifically inhibited NM2 motor activity using *para*-aminoblebbistatin (Bleb), a blebbistatin derivative that is more soluble and photostable (Várkuti et al., 2016). Bleb binds to the myosin motor domains, trapping them in an actin-detached state with hydrolyzed ATP. This blocks force generation without disassembling the filament network (Straight et al., 2003; Kovács et al., 2004; Rahman et al., 2018). Bleb treatment increased *β* (0.66 ± 0.05), whereas its effects on *T*_0_ (0.37 ± 0.06 mN m^−1^) and 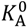 (0.016 ± 0.010 N m^−1^) were not significant (Figure 1 D). Since Bleb inhibits all NM2 isoforms, the slight decrease in contractile pre-stress and stiffness reflects the total motor contribution to the cortical mechanics, only part of which can be attributed to the rise in NM2A.

We conclude that the loss of γ-actin is not fully compensated by the higher levels of NM2A and β-actin at the apical cortex. Accordingly, the apical cortex of γ-actin-KO cells is softer and more fluid than that of WT cells, demonstrating that γ-actin is not functionally interchangeable with NM2A or β-actin and is essential for maintaining apical cortex mechanics.

### β-actin depletion leaves apical stiffness unchanged, whereas it is lowered in γ-actin depletion

The knockout of γ-actin demonstrated that this isoform sets the elastic resistance of the apical cortex and is not replaceable by higher levels of NM2A and/or β-actin at the apical cortex. Although both actin isoforms are present in distinct cellular structures and have non-redundant roles at epithelial junctions (Baranwal et al., 2012), their individual contributions to apical cortex mechanics have not been separated. To investigate the role of β-actin in mechanical homeostasis and elastic resistance, we depleted it using siRNA in WT MDCK II cells.

Following depletion, apical β-actin labeling was reduced, while NM2A and γ-actin labeling increased in the same cells (Figure 2 A). This agrees with the increased junctional intensity and protein levels of both proteins reported upon β-actin depletion (Maupérin et al., 2025b). Because siRNA-mediated depletion does not affect all cells of a monolayer equally, depleted and non-depleted cells are present side by side within the same region (Figure 2 A-C). For AFM measurements, transfected cells were identified by their pronounced BLOCK-iT™ Alexa Fluor™ Red Fluorescent Control signal, which correlates with reduced labeling of the targeted protein (Figure S3). Cortical tension is transmitted between neighboring cells through the apical junctional complex and mechanically distinct subpopulations within one monolayer have been shown to exert opposing forces on each other (Skamrahl et al., 2021). *T*_0_ measured on a depleted cell therefore reflects the prestressed state of its non-depleted neighbors as well. Under these conditions, we do not consider pre-stress a reliable readout of depleted cells alone. Although *T*_0_ remained unchanged upon β-actin depletion (Figure 2 D), we did not interpret this parameter in the siRNA experiments.

**Figure 2.**
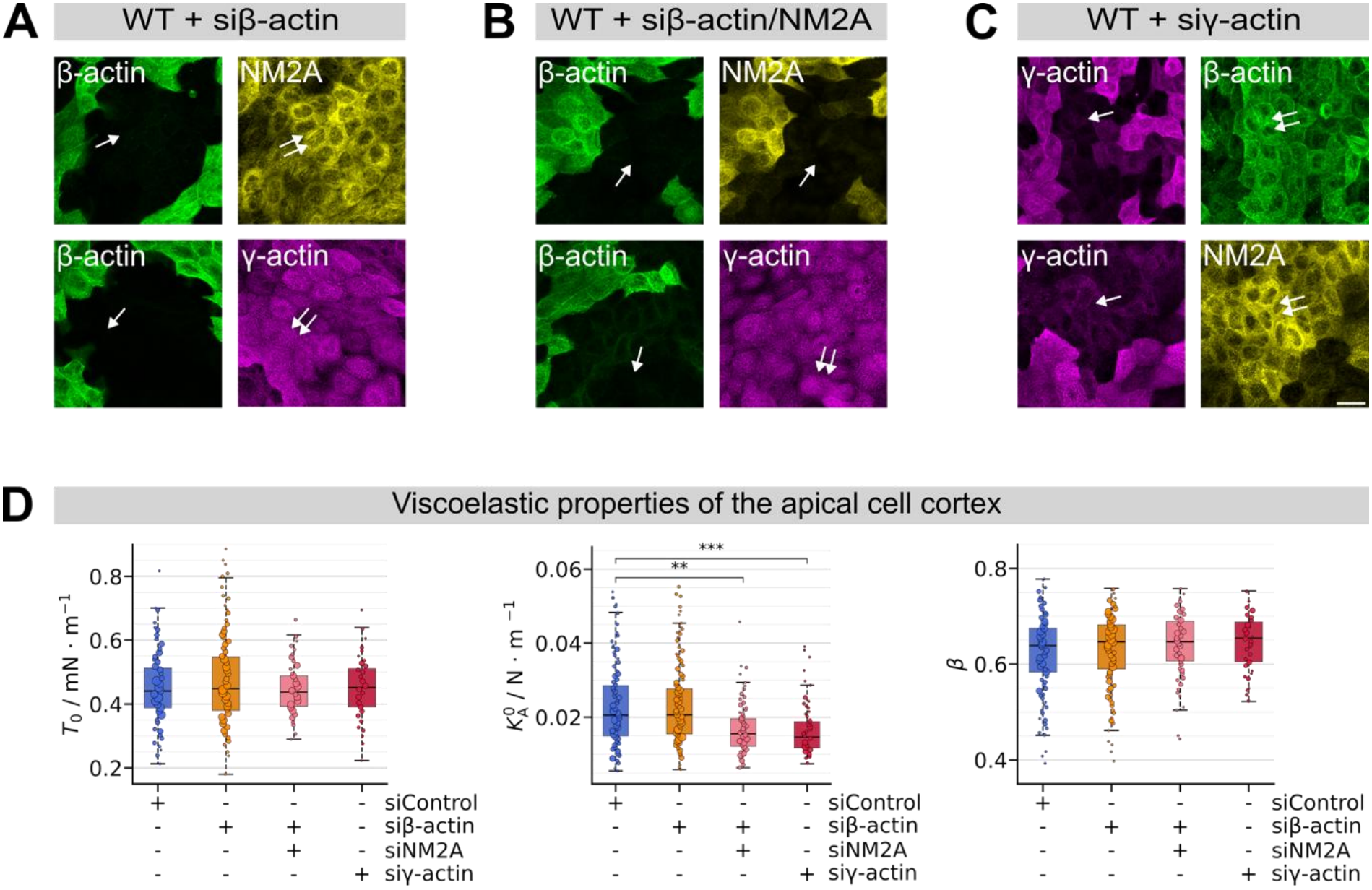
Depleting β-actin leaves apical cortical stiffness K_A_^0^ unchanged, whereas γ-actin depletion reduces it, despite the accumulation of compensatory isoforms in both conditions. A-C Representative confocal laser scanning microscopy (CLSM) apical sum intensity projections of wild-type (WT) MDCK II cells subjected to siRNA-mediated depletion of β-actin (A), β-actin together with non-muscle myosin 2A (NM2A) (B), or γ-actin (C), immunostained as indicated. Following β-actin depletion (A), β-actin (green) is reduced while NM2A (yellow) and γ-actin (magenta) labeling is increased. Upon co-depletion of β-actin and NM2A (B), both β-actin (green) and NM2A (yellow) are reduced while γ-actin (magenta) labeling is increased. After γ-actin depletion (C), γ-actin (magenta) is reduced while β-actin (green) and NM2A (yellow) labeling is increased. Single arrows indicate depletion of the targeted protein, and double arrows denote increased fluorescence labeling of the corresponding protein. Scale bar = 20 µm. D Contractile pre-stress *T*_0_ (left), area compressibility modulus 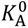 (center), and fluidity *β* (right) of the central apical cell cortex, measured by atomic force microscopy (AFM) nanoindentation, comparing WT cells treated with siControl (royal blue, *N* = 4, *m* = 6, *n* = 272), siβ-actin (dark orange, *N* = 4, *m* = 8, *n* = 332), siβ-actin and siNM2A combined (rosy coral, *N* = 3, *m* = 5, *n* = 153), or siγ-actin (crimson, *N* = 3, *m* = 4, *n* = 94). β-actin depletion leaves 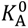 at the siControl level (median 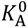 = 0.02 N m⁻¹ for both, *p* = 0.5088), whereas 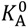 is reduced both by simultaneous depletion of β-actin and NM2A (*p* = 0.0024) and by depletion of γ-actin (*p* = 0.0002). Contractile pre-stress *T*_0_ and fluidity *β* remain at the siControl level in all three conditions (siβ-actin, *T*_0_: *p* = 0.6054, *β*: *p* = 0.7330; siβ-actin and siNM2A, *T*_0_: *p* = 0.8540, *β*: *p* = 0.2462; siγ-actin, *T*_0_: *p* = 0.8722, *β*: *p* = 0.1790). Boxes show the median and interquartile range, and whiskers extend to 1.5 times the interquartile range. Dots represent binned single-cell measurements, with marker area scaled to the number of cells per bin. Significance was assessed using a hierarchical bootstrap test: *** *p* < 0.001, ** *p* < 0.01, * *p* < 0.05. Throughout, *N* = number of biological replicates, *m* = total number of technical replicates and *n* = total number of cells.

Under siControl conditions (Figure 2 D) 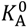 was lower, *β* was higher than under standard culture conditions, whereas *T*_0_ was virtually unaltered. A prolonged culture period is necessary for siRNA-mediated protein depletion, which increases cell density and reduces cell size. Both factors affect the mechanical response of MDCK II monolayers (Nehls et al., 2019). We therefore asked whether these shifts were caused solely by the longer culture time or the siRNA procedure itself. To distinguish between these possibilities, we first measured untransfected WT cells after the same extended culture period. In these cells, 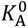 was reduced and *β* increased, while *T*_0_ remained unchanged relative to the values obtained under standard culture conditions (Figure S4).

Next, we tested whether the different substrates used in the siRNA experiments contributed to these shifts. Untransfected WT cells cultured on glass or tissue culture plastic for the same extended period showed comparable values for *T*_0_, 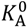, and *β* (Figure S4), indicating that the substrate did not measurably affect the apical mechanical parameters. This allows us to attribute the shifted absolute values observed in the siRNA experiments primarily to the prolonged culture period required for protein depletion while ruling out a substantial contribution from the substrate or the siRNA procedure itself.

Depleting β-actin left 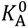 at the siControl level (0.021 ± 0.014 N m^−1^ versus 0.021 ± 0.011 N m^− 1^) (Figure 2 D). Cells with strongly reduced β-actin and increased γ-actin and NM2A labeling thus maintained apical stiffness. Since γ-actin forms the stiffer of the two isoform networks (Nietmann et al., 2023), its increase provides a plausible structural basis for the preserved stiffness and hence mechanical homeostasis.

The increase in NM2A labeling upon β-actin depletion may reflect an attempt of the cells to restore β-actin levels, given that NM2A drives β-actin expression (Maupérin et al., 2025b). To address the mechanical contribution of this increase directly rather than by inhibiting motor activity, we co-depleted β-actin and NM2A. Labeling of both proteins decreased while labeling of γ-actin remained elevated (Figure 2 B). 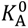 was reduced to 0.015 ± 0.007 N m^−1^ (Figure 2 D). *T*_0_ and *β* remained unchanged. Therefore, apical stiffness depends on NM2A even when γ-actin labeling is increased.

The unchanged stiffness following β-actin depletion may reflect a property of the isoform or a limitation of the method. To test this, we also depleted γ-actin by siRNA-mediated silencing. Depletion reduced apical γ-actin labeling and increased NM2A and β-actin labeling (Figure 2 C). This reproduced the compositional shift of γ-actin-KO cells at the apical cortex (Figure *1 C*). *Unlike with β-actin depletion,* 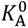 *decreased (0.015 ± 0.007 N m^−1^), while T_0_ and β* remained unchanged (Figure 2 D). Judging from the images, residual γ-actin labeling appeared more pronounced than residual β-actin labeling in the corresponding conditions (Figure 2 A-C), so that the mechanical effect was obtained despite apparently less complete depletion. siRNA-mediated depletion is therefore sufficient to reproduce the stiffness phenotype of the knockout, and the absence of an effect upon β-actin depletion is not simply a consequence of the transient approach.

In summary, the two actin isoforms differ in their mechanical role at the apical cortex. Depletion of β-actin is followed by an increase in γ-actin and NM2A, which maintains apical stiffness. In contrast, neither the depletion nor the knockout of γ-actin is fully compensated by the reciprocal increase in NM2A and β-actin, identifying γ-actin as essential for maintaining mechanical homeostasis.

### NM2B acts as a structural stabilizer that sets cortical stiffness and fluidity without changing overall pre-stress

To assess compositional changes under the same conditions used for our mechanical measurements of γ-actin-KO cells, we extended the quantitative analysis of apical RFI to NM2B-KO cells in pure monolayers. In these cells, we quantified γ-actin instead of the absent NM2B.

Figure 3 A confirms the absence of NM2B in the knockout clone used throughout this study (Maupérin et al., 2025a). In mixed cultures, KO cells showed no NM2B signal, whereas neighboring WT cells showed a strong fluorescence signal (single arrow).

**Figure 3.**
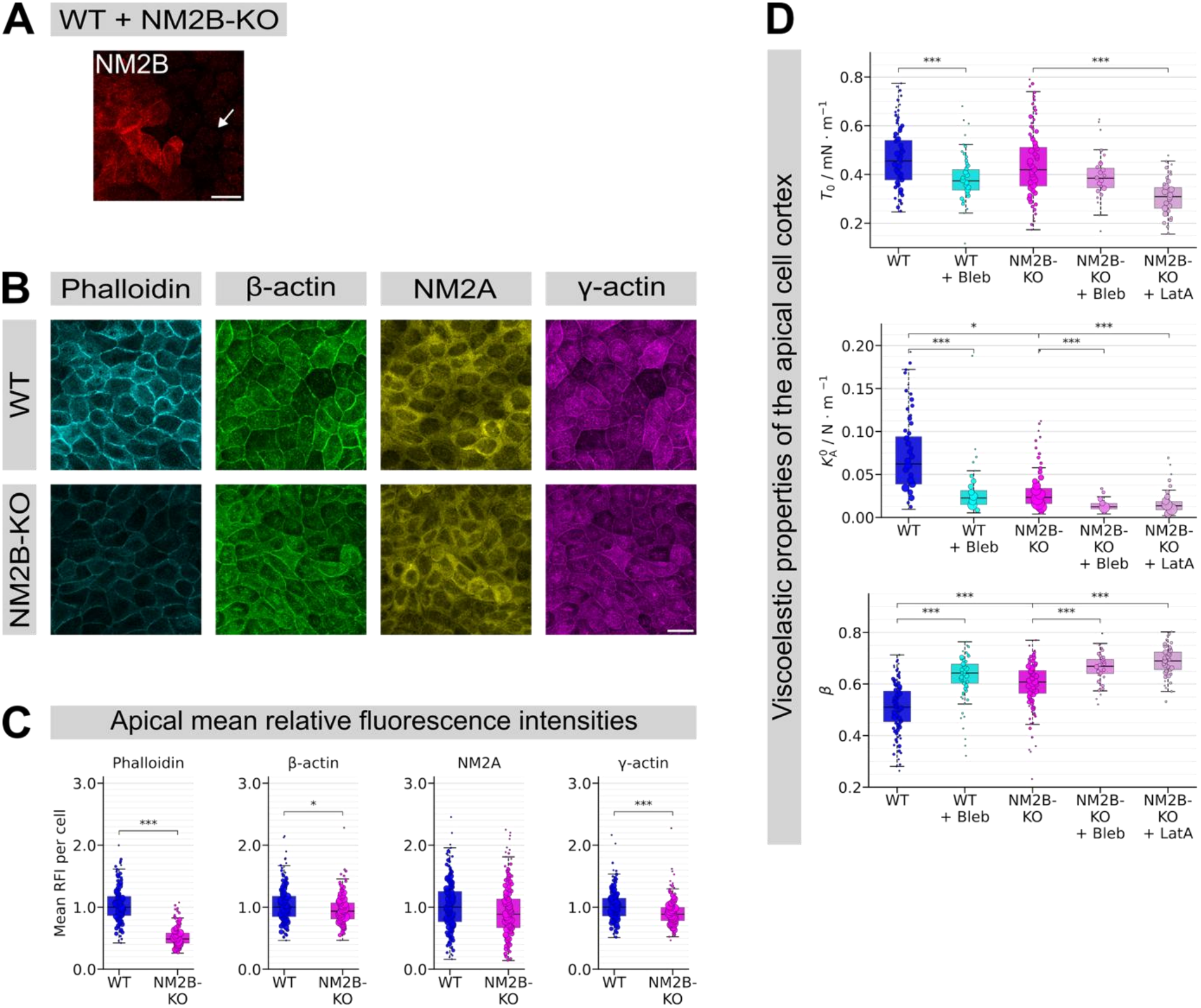
Loss of NM2B reduces apical F-actin fluorescence intensity and cortical stiffness *K*_A_^0^ but preserves pre-stress *T*_0_. **A** Representative confocal laser scanning microscopy (CLSM) apical sum intensity projection of a mixed culture of wild-type (WT) and non-muscle myosin 2B-knockout (NM2B-KO) MDCK II cells, immunostained for NM2B (red). A single arrow indicates knockout of the targeted protein. **B** Exemplary CLSM apical sum intensity projections of WT and NM2B-KO MDCK II cells, immunostained for phalloidin-labeled F-actin (cyan), β-actin (green), non-muscle myosin 2A (NM2A, yellow), and γ-actin (magenta). **A, B** Scale bars = 20 µm. **C** Quantification of apical mean relative fluorescence intensity (RFI) per cell for the four stainings shown in **B**, comparing WT (blue) and NM2B-KO (magenta) cells. For each staining, values were normalized to the respective WT median. In NM2B-KO cells, apical mean RFI is reduced for phalloidin-labeled F-actin (*p* < 0.0002, *N* = 2, *m* = 2; WT: *n* = 551, NM2B-KO: *n* = 549), β-actin (*p* = 0.0414, *N* = 3, *m* = 4; WT: *n* = 676, NM2B-KO: *n* = 752), and γ-actin (*p* = 0.0004, *N* = 3, *m* = 4; WT: *n* = 676, NM2B-KO: *n* = 752), whereas NM2A is unchanged (*p* = 0.2722, *N* = 3, *m* = 3; WT: *n* = 856, NM2B-KO: *n* = 841). **D** Contractile pre-stress *T*_0_ (top), area compressibility modulus 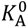 (center), and fluidity *β* (bottom) of the central apical cell cortex, measured by atomic force microscopy (AFM) nanoindentation, comparing WT (blue, *N* = 3, *m* = 7, *n* = 326), WT + *para*-aminoblebbistatin (Bleb) (cyan, *N* = 2, *m* = 4, *n* = 165), NM2B-KO (magenta, *N* = 5, *m* = 8, *n* = 418), NM2B-KO + Bleb (orchid, *N* = 2, *m* = 4, *n* = 101), and NM2B-KO + LatA (plum, *N* = 3, *m* = 6, *n* = 192). Relative to WT, NM2B-KO cells show reduced cortical stiffness 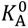 (*p* = 0.0100) and increased fluidity (*p* < 0.0002), while pre-stress is only marginally lower and not significantly changed (*p* = 0.9244). Bleb treatment reduces *T*_0_ (*p* = 0.0002) and 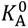 (*p* < 0.0002) and increases *β* (*p* < 0.0002) in WT cells. In NM2B-KO cells, Bleb further reduces 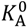 (*p* < 0.0002) and increases *β* (*p* < 0.0002). *T*_0_ decreases modestly without reaching significance (*p* = 0.2052). However, upon LatA treatment, *T*_0_ is also strongly reduced alongside 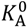, and there is a marked increase in *β* (all *p* < 0.0002). **C, D** Boxes show median and interquartile range, and whiskers extend to 1.5 times the interquartile range. Dots represent binned single-cell measurements, with marker area scaled to the number of cells per bin. Indicated significance levels were obtained from a hierarchical bootstrap test: *** *p* < 0.001, ** *p* < 0.01, * *p* < 0.05. Throughout, *N* = number of biological replicates, *m* = total number of technical replicates and *n* = total number of cells.

The apical phalloidin RFI was lower in NM2B-KO cells than in WT cells (Figure 3 B, C). Both β- and γ-actin isoforms showed decreased apical RFI. However, the reduction in γ-actin was more notable than that in β-actin. In contrast, apical NM2A RFI remained unchanged. As for γ-actin-KO cells, NM2B-KO cells covered cell areas of 100 – 700 µm^2^, and the significant differences in apical RFI relative to WT were present across this entire range (Figure S1) indicating that they do not result from differences in cell size. This, together with the unchanged apical NM2B RFI in γ-actin-KO cells despite their increased apical NM2A RFI (Figure 1 C), suggests that the apical levels of the two NM2 isoforms are set independently of one another. The loss of NM2B therefore leads to a loss of filamentous actin of both isoforms specifically at the apical cortex, in contrast to the junctions, where isoform levels are preserved.

Compared with WT, NM2B-KO cells showed a markedly reduced 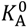 (median ± SD: 0.023 ± 0.020 N m^−1^ versus 0.062 ± 0.040 N m^−1^) and an increased *β* (0.61 ± 0.07 versus 0.51 ± 0.09), while *T*_0_ remained largely unchanged (0.42 ± 0.12 mN m^−1^ versus 0.46 ± 0.11 mN m^−1^) (Figure 3 D). Thus, the loss of NM2B softens and fluidizes the apical cortex without altering its pre-stress.

To relate this phenotype to general myosin motor activity, we inhibited all NM2 isoforms using Bleb. In WT cells, Bleb reduced *T*_0_ (0.37 ± 0.08 mN m^−1^) and 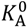 (0.023 ± 0.018 N m^−1^), while increasing *β* (0.64 ± 0.07) (Figure 3 D). Inhibiting all myosin motors therefore lowers pre-stress, whereas removing NM2B alone does not. This indicates that the contractile pre-stress of the apical cortex is carried by NM2 isoforms other than NM2B. For 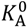 and *β*, in contrast, Bleb-treated WT cells reached values close to those of untreated NM2B-KO cells. This identifies NM2B as a major contributor to cortical stiffness and fluidity. However, motor activity beyond NM2B remains relevant. Bleb further reduced 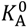 (0.012 ± 0.006 N m^−1^) and increased *β* (0.67 ± 0.05) in NM2B-KO cells, while *T*_0_ was not measurably affected (0.39 ± 0.07 mN m^−1^). This dissociation mirrors the marginal effect of Bleb on *T*_0_ in γ-actin-KO cells (Figure 1 D). Both knockouts have reduced apical F-actin RFI (Figure 1 C; Figure 3 C), a point we return to in the Discussion.

Given the reduced apical phalloidin RFI in NM2B-KO cells, we explored the extent to which remaining mechanical properties of the knockout cortex depend on the actin network. LatA treatment reduced *T*_0_ (0.31 ± 0.06 mN m^−1^) and 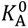 (0.013 ± 0.011 N m^−1^) in NM2B-KO cells and increased *β* (0.69 ± 0.05) (Figure 3 D). Unlike motor inhibition, which had no significant effect on *T*_0_, depolymerization of the actin network substantially lowered the pre-stress.

Together with the actomyosin perturbations in γ-actin-KO cells (Figure 1 D), these results indicate that the actin network and the myosin motors impact the apical cortex differently when one actin or one myosin isoform is missing. In both knockouts, non-specific NM2 inhibition with Bleb lowered *T*_0_ less than in WT cells (Figure 1 D; Figure 3 D). The effect on 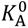 differed between the two knockouts. In γ-actin-KO cells, Bleb only marginally affected 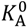, whereas in NM2B-KO cells it lowered 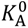 and increased *β*, showing that the remaining NM2 isoforms still contribute to cortical stiffness and fluidity. In contrast, depolymerization of the actin network using LatA reduced *T*_0_ and 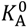 and increased *β* in both knockouts. Therefore, the motor contribution to pre-stress is reduced in both knockouts, which share a diminished apical F-actin content, whereas the actin network continues to carry pre-stress after the loss of γ-actin or NM2B.

In summary, NM2B maintains the apical F-actin network and contributes to the elastic resistance and dissipation of the cortex, but not its pre-stress. The latter depends on overall NM2 motor activity, presumably of NM2A and/or NM2C, acting on an intact actin network. This is consistent with the higher duty ratio of NM2B compared with NM2A, which favors a load-bearing, crosslinking role over the generation of contractile stress.

### NM2A contributes to apical cortical stiffness in the presence and absence of γ-actin

The inhibition of all NM2 isoforms using Bleb and the knockout of NM2B demonstrated that myosin motor activity contributes to the mechanics of the apical cortex. Because Bleb inhibits NM2A and NM2B together, the comparison with NM2B-KO cells already points to a contribution of NM2A, particularly to pre-stress. To isolate NM2A’s contribution directly, we targeted NM2A using siRNA in WT cells (Figure 4 A). Apical NM2A RFI is increased in γ-actin-KO cells (Figure 1 C), raising the possibility that this additional NM2A sustains part of the residual stiffness of the knockout cortex. We applied the same depletion in the γ-actin-KO background (Figure 4 B). Following siRNA silencing of NM2A, we observed a decrease in apical labeling of NM2A and β-actin (single arrow) in WT and γ-actin-KO cells, consistent with the previously reported feedback circuit (Maupérin et al., 2025b). In WT cells, NM2A depletion also lowered apical γ-actin labeling (Figure 4 A), although γ-actin is not part of the circuit linking NM2A to β-actin expression. NM2B-KO cells showed a similar loss of both actin isoforms at the apical cortex (Figure 3C), suggesting that NM2 isoforms help maintain apical F-actin.

**Figure 4.**
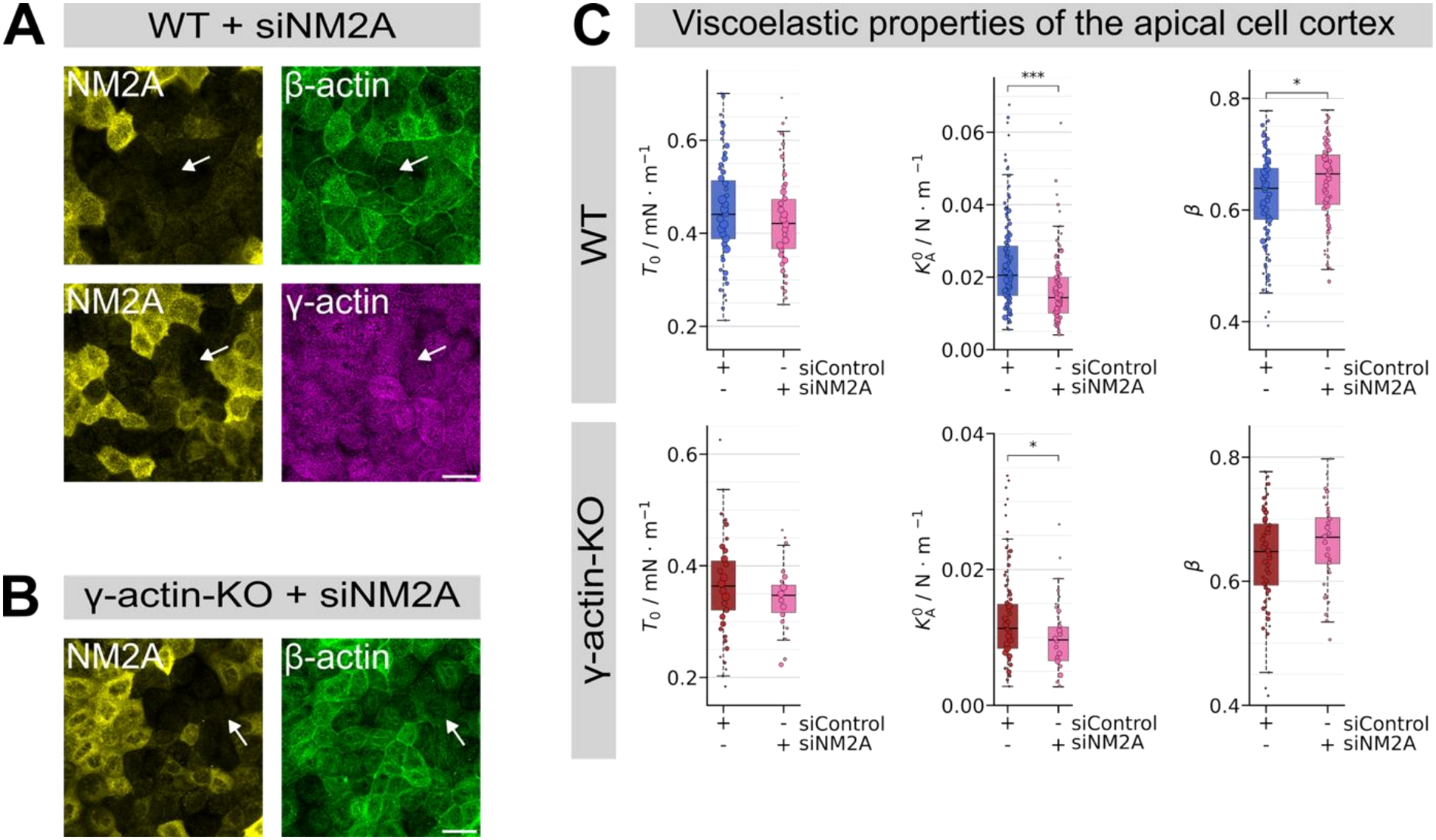
NM2A depletion reduces apical β-actin labeling and cortical stiffness in both WT and γ-actin-KO MDCK II cells. **A, B** Representative confocal laser scanning microscopy (CLSM) apical sum intensity projections of wild-type (WT) (**A**) and γ-actin-knockout (γ-actin-KO) (**B**) MDCK II cells subjected to siRNA-mediated depletion of non-muscle myosin 2A (NM2A), immunostained as indicated. In both cell lines, NM2A depletion reduces NM2A (yellow) and β-actin (green) labeling, whereas γ-actin (magenta) labeling in WT cells is also reduced. Single arrows indicate reduced fluorescence labeling of the corresponding protein. Scale bars = 20 µm. **C** Contractile pre-stress *T*_0_ (left), area compressibility modulus 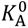 (center), and fluidity *β* (right) of the central apical cell cortex, measured by atomic force microscopy (AFM) nanoindentation. Top row: WT cells treated with siControl (royal blue, *N* = 4, *m* = 6, *n* = 272) or siNM2A (hot pink, *N* = 3, *m* = 6, *n* = 195). Bottom row: γ-actin-KO cells treated with siControl (dark red, *N* = 4, *m* = 5, *n* = 169) or siNM2A (pink, *N* = 2, *m* = 3, *n* = 79). In WT cells, NM2A depletion reduces 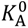 (*p* = 0.0002) and increases *β* (*p* = 0.0362), whereas *T*_0_ remains at the siControl level (*p* = 0.5744). In γ-actin-KO cells, NM2A depletion reduces 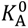 (*p* = 0.0128), whereas *T*_0_ (*p* = 0.3510) and *β* (*p* = 0.1394) remain at the siControl level. Boxes show the median and interquartile range, and whiskers extend to 1.5 times the interquartile range. Dots represent binned single-cell measurements, with marker area scaled to the number of cells per bin. Significance was assessed using a hierarchical bootstrap test: *** *p* < 0.001, ** *p* < 0.01, * *p* < 0.05. Throughout, *N* = number of biological replicates, *m* = total number of technical replicates and *n* = total number of cells.

To relate these compositional changes to cortical mechanics, we first compared the siControl conditions. WT cells showed a pre-stress *T*_0_ of 0.44 ± 0.10 mN m⁻¹ and an area compressibility modulus 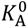 of 0.021 ± 0.011 N m⁻¹, whereas γ-actin-KO cells retained the lower values observed in non-depleted cells (*T*_0_: 0.36 ± 0.07 mN m⁻¹; 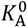: 0.011 ± 0.007 N m⁻¹) (Figure S5). This demonstrates that the siRNA procedure preserves the mechanical phenotype of the knockout observed in Figure 1 D.

Upon NM2A depletion, WT and γ-actin-KO cells showed only a slight drop in *T*_0_ (0.42 ± 0.08 mN m⁻¹ and 0.35 ± 0.05 mN m⁻¹, respectively), in line with the limited resolution of pre-stress under siRNA conditions discussed above. 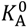 decreased in WT cells from 0.021 ± 0.011 N m⁻¹ to 0.014 ± 0.009 N m⁻¹ and in γ-actin-KO cells from 0.011 ± 0.007 N m⁻¹ to 0.010 ± 0.006 N m⁻¹ (Figure 4 C). The absolute reduction in area compressibility modulus 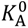 was considerably smaller in the KO background, which is consistent with the diminished mechanical impact of myosin motor perturbations when the stiffer γ-actin network is absent. Energy dissipation *β* increased significantly in WT cells but showed only a slight, non-significant increase in γ-actin-KO cells.

We infer that NM2A contributes to apical cortex stiffness in the presence and absence of γ-actin. We further suspect that NM2A rather than β-actin is the dominant mechanical determinant in this circuit. 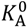 remained unchanged upon depletion of β-actin alone (Figure 2 D), whereas depletion of NM2A reduced it to the level reached upon co-depletion of both (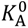 = 0.014 ± 0.009 N m⁻¹ versus 0.015 ± 0.007 N m⁻¹; Figure 2 D and Figure 4 C).

### Loss of NM2B, but not of γ-actin, reduces apical membrane tension

In the tension-based model, pre-stress is the sum of two contributions,

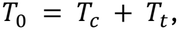

where *T*_c_ is the cortical tension of the actomyosin layer and *T*_t_ is the membrane tension. The latter comprises the in-plane tension of the plasma membrane and its adhesion to the cytoskeleton (Cordes et al., 2020; Hubrich et al., 2020). In MDCK II cells, this adhesion is mediated largely by ezrin, whose removal lowers membrane tension (Brückner et al., 2015). To separate the two contributions, we determined *T*_t_ independently of *T*_0_ from membrane tethers pulled from the apical surface during retraction of the cantilever. Tethers appear as force plateaus in the retraction curve, and the height of the last plateau before rupture gives the tether force *F*_t_, from which *T*_t_ was calculated (Figure S2 B; see Materials and Methods for details). In WT cells, *T*_t_ was 0.149 ± 0.077 mN m⁻¹ (median ± SD) and thus accounted for roughly one-third of the overall pre-stress *T*_0_. *T*_t_ was unchanged in γ-actin-KO cells (0.153 ± 0.089 mN m⁻¹) but reduced in NM2B-KO cells (0.121 ± 0.053 mN m⁻¹) (Figure S2 C). In WT cells, LatA and Bleb both lowered *T*_t_ (0.098 ± 0.032 mN m⁻¹ and 0.129 ± 0.067 mN m⁻¹, respectively) (Figure S2 C), in parallel with their effect on *T*_0_ (Figure 1 D; Figure 3 D).

Estimated by difference, *T*_c_ was reduced from approximately 0.31 mN m⁻¹ in WT to 0.24 mN m⁻¹ in γ-actin-KO cells, but remained at approximately 0.30 mN m⁻¹ in NM2B-KO cells. The loss of γ-actin thus lowers *T*_0_ while *T*_t_ is preserved, whereas the loss of NM2B lowers *T*_t_ without a significant change in *T*_0_.

## Discussion

The apical cortex of epithelial cells is a thin, continuously remodeled actomyosin layer that determines how mechanical loads are resisted and dissipated at the tissue surface (Klingner et al., 2014; Perez-Tirado et al., 2025b). Of its main components, the cytoplasmic actin isoforms β- and γ-actin and the non-muscle myosin 2 isoforms NM2A and NM2B, only the mechanical roles of γ-actin and NM2B had begun to emerge (Maupérin et al., 2025b; a). Combining quantitative fluorescence analysis of the apical cortex with AFM indentation-relaxation on the same cell lines allowed us to determine the contributions of all four components to pre-stress *T*_0_, area compressibility modulus 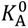, and energy dissipation *β* within one framework (Figure 5 A-F). In addition, we analyzed tether rupture events during the cantilever retraction to isolate the contribution of membrane tension *T*_t_ from pre-stress. Three main conclusions emerge. First, we find that 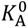 depends on the identity of the actin isoform: it requires γ-actin (Figure 5 B), whereas the loss of β-actin is compensated by the increased expression and apical accumulation of γ-actin and NM2A (Figure 5 D). Second, the two myosin isoforms divide their roles: NM2B acts as a load-bearing crosslinker that sets 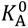 and *β* but not pre-stress *T*_0_ (Figure 5 C), while NM2A contributes to 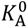 (Figure 5 E). Third, actin network and myosin motors depend on each other: both myosins maintain apical F-actin (Figure 5 C, E), motor-generated pre-stress requires an intact network (Figure 5 F), and a substantial part of the pre-stress is carried by the filament network independently of myosin motor activity. This pre-stress comprises a cortical and a membrane contribution, which are affected in opposite ways by the loss of γ-actin and NM2B (Figure 5 B, C).

**Figure 5.**
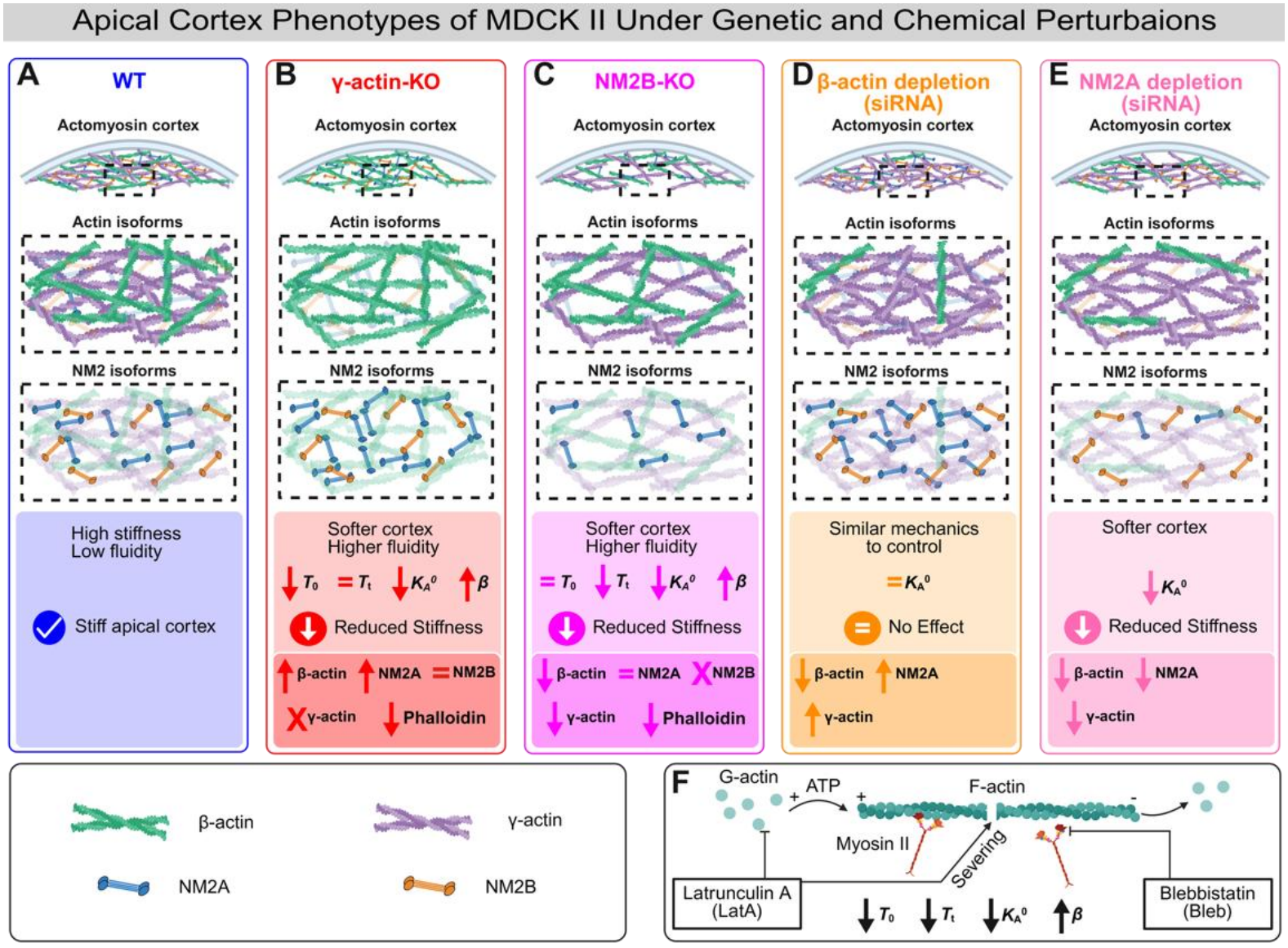
Schematic summary of MDCK II apical cortex composition and mechanics across actin isoform and non-muscle myosin 2 perturbations. Schematic representation of the apical cell cortex of MDCK II cells for wild-type (WT; A), γ-actin-knockout (γ-actin-KO; B), non-muscle myosin 2B knockout (NM2B-KO; C), and WT cells subjected to siRNA-mediated depletion of β-actin (D) or non-muscle myosin 2A (NM2A; E) from left to right. For each condition, the upper panel illustrates the apical actomyosin cortex at the cell scale, and the boxed insets displays the proposed network composition, in which β-actin (green), γ-actin (purple), NM2A (blue), and NM2B (orange) are shown. The upper inset (actin isoforms) depicts the β- and γ-actin network, and the lower inset (NM2 isoforms) depicts the NM2A and NM2B minifilaments. In each inset, the respective other network component is shown semi-transparently in the background. Filament and minifilament densities qualitatively reflect the observed changes in fluorescence intensity and are not drawn to scale. The lower part summarizes the phenotype relative to the respective control, either WT or WT + siControl. The upper colored box shows the mechanical phenotype, comprising the contractile pre-stress *T*_0_, the membrane tension *T*_t_ determined from tether rupture events, the area compressibility modulus 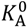, and the fluidity *β*. The lower colored box shows the associated changes in apical fluorescence intensity of the respective stainings. Only parameters that were determined for the respective condition are shown. Arrows indicate an increase (↑) or a decrease (↓) in values, whilst equal signs (=) denote that values are unchanged, and crosses (×) represent the absence of the knocked-out protein. The pharmacological perturbations of the cortex are presented in the lower right panel (F). Latrunculin A (LatA) sequesters G-actin, thereby preventing its incorporation into F-actin while promoting filament severing. Blebbistatin (Bleb) inhibits myosin II motor activity. Both treatments reduce *T*_0_, *T*_t_, and 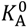 and increase *β*. Created in https://BioRender.com.

Here, removing γ-actin lowered 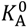 to approximately one-third of the WT value (Figure 1 D; Figure 5 B) and reduced the apical F-actin content (phalloidin RFI, Figure 1 C), although total actin levels remained unchanged (Maupérin et al., 2025b). The feedback circuit triggered by the loss of γ-actin, in which NM2A upregulation drives the accumulation of β-actin (Maupérin et al., 2025b), thus remodels the composition of the cortex without restoring its mechanics (Figure 5 B). Depleting β-actin, in contrast, is compensated by elevated expression of γ-actin and NM2A (Maupérin et al., 2025b) recruited to the apical domain (Figure 2 A; Figure 5 D). This restores mechanical homeostasis, as revealed by AFM indentation (Figure 2 D; Figure 5 D). This outcome is expected, because purified γ-actin was found to form stiffer and more highly connected networks than β-actin, which was attributed to transient crosslinking between the filaments’ N-termini mediated by Mg^2+^ (Nietmann et al., 2023). NM2A increased both after γ-actin loss and after β-actin depletion (Figure 5 B, D), so the different mechanical outcomes arise from the actin isoform that accumulates rather than from the myosin motors present. A higher amount of β-actin, which forms the softer network, cannot substitute for γ-actin. Therefore, 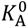 depends on which actin isoform builds the network rather than on the total amount of filamentous actin.

The two myosin isoforms divide their mechanical roles in a manner consistent with their kinetics. The knockout of NM2B reduced 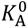 and increased *β* without significantly changing *T*_0_ (Figure 3 D; Figure 5 C), whereas inhibiting all NM2 isoforms with Bleb also lowered pre-stress in WT cells (Figure 3 D; Figure 5 F). Removing NM2B alone therefore does not reproduce the loss of pre-stress caused by inhibiting all NM2 isoforms, which points to the remaining isoforms, NM2A and NM2C, acting as the myosin motors that set pre-stress. In NM2B-KO cells, Bleb can only act on these isoforms, and it still lowered 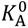 and increased *β* (Figure 3 D), showing that they remain mechanically active in the absence of NM2B. Conversely, increasing myosin activity with the phosphatase inhibitor calyculin A raises *T*_0_ of free-standing MDCK II monolayers (Perez-Tirado et al., 2025a). The pre-stress therefore follows myosin motor activity, but not the presence of NM2B, although NM2B affects its membrane contribution (see below).

Since the knockout of NM2B affects neither the total protein expression levels of NM2A nor those of NM2C (Maupérin et al., 2025a), the preserved pre-stress is most likely carried by these isoforms. Compared with NM2A, NM2B has a higher duty ratio and remains bound to actin for a larger fraction of its ATPase cycle (Wang et al., 2003; Norstrom et al., 2010; Melli et al., 2018). Under resisting load, the rate of ADP release, and with it the rate of detachment from actin, is reduced 12-fold for NM2B compared with 5-fold for NM2A, relative to the unloaded state (Kovács et al., 2007). NM2B is therefore better suited to serve as a load-bearing crosslink than as a source of pre-stress, consistent with the reduced 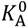 and the increase in *β* upon its removal (Figure 3 D; Figure 5 C). NM2A also contributes to 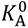. Its depletion lowered the area compressibility modulus in WT cells (Figure 4 C; Figure 5 E), whereas depletion of β-actin did not (Figure 2 D; Figure 5 D), suggesting that NM2A rather than β-actin is the mechanically relevant component of the NM2A-β-actin circuit. Whether NM2A also sets pre-stress could not be tested directly, because *T*_0_ is not resolved in the mosaic monolayers obtained by siRNA-mediated depletion (see below).

Beyond generating force, both myosins maintain the apical actin network. Depleting NM2A reduced the apical recruitment of both β- and γ-actin (Figure 4 A; Figure 5 E), mirroring the loss of both actin isoforms in NM2B-KO cells (Figure 3 C; Figure 5 C). The reduction of γ-actin is noteworthy because γ-actin is not part of the feedback circuit that controls β-actin expression (Maupérin et al., 2025b), and it is consistent with the lack of a preferential binding affinity of NM2A for either actin isoform (Müller et al., 2013). At the same time, the two myosins did not affect the accumulation of each other at the apical cortex. Apical RFI of NM2B remained unchanged in γ-actin-KO cells despite the increase in NM2A (Figure 1 C; Figure 5 B), and apical RFI of NM2A remained unchanged in NM2B-KO cells (Figure 3 C; Figure 5 C). NM2A and NM2B thus retain apical F-actin independently of each other and of its isoform composition, plausibly by organizing actin filaments into a crosslinked network rather than by acting on F-actin assembly. This dual role links the myosin motors to the isoform effects described above. Part of the decreased area compressibility modulus upon NM2A depletion in WT cells may result from the accompanying loss of γ-actin, which would explain why the same siRNA silencing had a much smaller mechanical effect in γ-actin-KO cells (Figure 4 C). Conversely, co-depleting β-actin and NM2A lowered 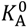 to the same level as depleting NM2A alone, although apical labeling of γ-actin was elevated (Figure 2 B, D; Figure 4 C). A γ-actin-rich network therefore does not compensate for the loss of NM2A, nor does additional NM2A compensate for the loss of γ-actin. A high 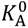 requires both (Figure 5 B, D, E).

The interdependence of network and myosin motors also governs how the cortex responds to acute perturbations with Bleb and latrunculin A (LatA) (Figure 5 F). Inhibiting overall NM2 motor activity with Bleb in WT cells lowered 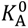 to the level of untreated γ-actin-KO and NM2B-KO cells (Figure 1 D, Figure 3 D) and depolymerizing the actin network with LatA reduced it further in all three cell lines. Because Bleb inhibits all NM2 isoforms, this agreement does not identify the isoform responsible. In NM2B-KO cells, Bleb lowered 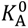 further (Figure 3 D), so the motor contribution to 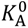 is not limited to NM2B. Network and myosin motors therefore both contribute to 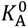, but not interchangeably. In contrast to 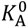, the myosin motor contribution to pre-stress, in turn, depended on the state of the network. Bleb lowered *T*_0_ by 0.081 mN m^−1^ in WT cells, but only by 0.024 mN m^−1^ and 0.035 mN m^−1^ in γ-actin-KO and NM2B-KO cells, respectively, the two cell lines with reduced apical F-actin (Figure 1 C, D; Figure 3 C, D; Figure 5 B, C). Under Bleb, *T*_0_ converged to similar values of 0.37 mN m^−1^ in WT and γ-actin-KO cells and 0.39 mN m^−1^ in NM2B-KO cells (Figure 1 D; Figure 3 D). This points to a motor-independent baseline of pre-stress that is largely unaffected by the loss of γ-actin or NM2B. The knockouts therefore differ from WT mainly in the motor-generated part of *T*_0_, which is smaller from the outset and leaves less for Bleb to remove. Motor-generated pre-stress thus requires an intact network through which force can be transmitted, and this requirement is lost well before the actin filaments are fully removed. This also explains why the additional NM2A in γ-actin-KO cells (Figure 5 B) did not translate into a corresponding contractile contribution. Reconstituted actomyosin networks behave similarly. Less connected β-actin networks produce many small, locally dispersed contraction foci, whereas better-connected γ-actin networks form larger asters indicative of network-spanning contraction (Nietmann et al., 2023). Contractility in such systems is governed by network connectivity rather than motor abundance (Ennomani et al., 2016; Alvarado et al., 2017), and myosin activity in turn remodels the network on which it acts, so that stiffening and motor-driven reorganization occur together (Çiçek et al., 2026). In cells, cortical tension likewise depends on actin network architecture alongside myosin activity, as poorly connected networks cannot build up myosin-induced stress (Chugh et al., 2017).

In contrast to overall myosin motor inhibition, depolymerization of the actin network markedly reduced *T*_0_ in both knockouts (Figure 1 D; Figure 3 D; Figure 5 F). A substantial fraction of the pre-stress thus persists in a cortex lacking γ-actin or NM2B and is carried by the actin network rather than by myosin motor contraction. As shown above, this pre-stress comprises a cortical contribution *T*_c_ and a membrane contribution *T*_t_. The membrane tension is dominated by the actin-dependent coupling between the plasma membrane and the cortex, i.e., by adhesion and/or linker friction, and therefore reports this coupling rather than the in-plane membrane tension alone. Bleb and LatA alter the coupling and the cortical tension together, which is why *T*_0_ and *T*_t_ follow parallel trends under these treatments (Figure 1 D; Figure 3 D; Figure 5 F; Figure S2 C). The knockouts, in contrast, partly uncouple the two contributions. The two KOs thus affect pre-stress in opposite ways. In γ-actin-KO cells, *T*_0_ decreased while *T*_t_ was preserved (Figure 1 D; Figure 5 B; Figure S2 C), placing the loss of pre-stress in the cortical tension *T*_c_. In NM2B-KO cells, the slight, non-significant decrease in *T*_0_ is of similar magnitude as the reduction in *T*_t_ (Figure 3 D; Figure 5 C; Figure S2 C), indicating that *T*_c_ is preserved. γ-actin therefore acts mainly on the cortical tension, whereas NM2B acts mainly on the attachment of the membrane to the cortex that sustains *T*_t_. The preserved *T*_t_ in γ-actin-KO cells may partly reflect compensation, because the increased apical NM2A and β-actin RFI (Figure 1 C; Figure 5 B) could maintain membrane-cortex coupling in the absence of γ-actin. In NM2B-KO cells, apical β- and γ-actin are both reduced (Figure 3 C; Figure 5 C), and neither NM2A nor β-actin is increased. Since apical phalloidin RFI was reduced in both knockouts but *T*_t_ only in NM2B-KO cells (Figure 5 B, C), membrane tension does not simply follow the amount of apical filamentous actin or the presence of γ-actin, but is sustained by NM2B, possibly together with the compensating isoforms. As a long-attached crosslinker, NM2B may stabilize the actin layer to which the plasma membrane is anchored, for instance through ezrin, and thereby set the adhesion contribution to *T*_t_. Depolymerization removes this anchoring layer together with the cortical tension, which explains why LatA lowered pre-stress more strongly than the loss of γ-actin or motor inhibition, despite their pronounced effects on 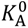.

Three limitations should be noted. First, unlike a knockout, siRNA silencing was incomplete, and residual labeling of the targeted proteins remained visible (Figure 2 A-C; Figure 4 A, B). The effects of depletion may therefore underestimate those of a complete loss. β-actin and NM2A were addressed by depletion rather than knockout, as both isoforms contribute to the assembly and barrier function of epithelial junctions. Loss of NM2A disrupts adherens junctions, tight junctions, and desmosomes in MDCK cells and delays the establishment of the epithelial barrier, while depletion of NM2B leaves barrier formation and junctional remodeling unaffected (Ivanov et al., 2007, 2022; Ozawa, 2018). Complete loss of β-actin is embryonic lethal in mice, whereas γ-actin null animals remain viable (Baranwal et al., 2012; Ivanov et al., 2022). Transient depletion therefore allowed these isoforms to be assessed in monolayers that still formed and polarized. Depletion also produced mosaic monolayers, in which tension is transmitted between neighboring cells (Skamrahl et al., 2021), so pre-stress was not interpreted in the siRNA experiments. In addition, the prolonged culture period required for depletion shifted the absolute values of 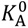 and *β* in siControl cells relative to standard culture conditions (Figure 2 D; Figure S4). Second, a knockout reflects the net outcome after compositional remodeling, whereas Bleb and LatA act on the components present, so the contribution of a missing component may exceed what its knockout suggests. Third, apical fluorescence intensity reports the abundance of a component, not the architecture of the network it forms. The role of network connectivity is therefore inferred from mechanical data and in vitro studies, not observed directly.

Taken together, the mechanical properties of the apical cortex depend more on which components are present and how they are connected than on their abundance. Changes in isoform composition can preserve 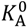, i.e., mechanical homeostasis, as upon the depletion of β-actin (Figure 5 D), but fail to do so upon the loss of γ-actin (Figure 5 B), which plays the essential role here. Among the myosin motors, NM2B supports 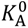 as a load-bearing crosslinker and is required for sustained membrane tension (Figure 5 C), whereas cortical tension *T*_c_ depends on the other NM2 isoforms and on γ-actin. Myosins contribute to cortical mechanics mainly when acting on an intact, connected actin network, which they in turn help maintain (Figure 5 C, E, F). The actin network also carries a substantial part of the pre-stress *T*_0_ independently of the myosin motors, partly through the membrane tension *T*_t_ that depends on NM2B. Since the relative expression of the two cytoplasmic actin isoforms changes in epithelial cells during disease progression (Dugina et al., 2015), isoform composition may allow the mechanics of the apical cortex to be tuned independently of its total actin and myosin content, thereby influencing cell and tissue behavior.

## Materials and methods

### Cell culture

Madin-Darby canine kidney cells (strain II, MDCK II) were maintained in minimum essential medium (MEM) containing 2 mM GlutaMAX™ and 10% Fetal Bovine Serum Premium (FBS), called M10F⁻ in the following, in a humidified incubator at 37°C and 5% CO_2_. MDCK II cells were passaged with trypsin/EDTA solution (0.25%/ 0.02% in phosphate buffered saline without Ca^2+^ and Mg^2+^, PBS^−−^) every two to three days.

WT MDCK II cells and the γ-actin-KO (clone #3G9) and NM2B-KO (clone #A6) cell lines derived from them by CRISPR/Cas9 gene editing were provided by the Citi laboratory (University of Geneva) and have been described previously (Maupérin et al., 2025b; a). Loss of the targeted protein was confirmed by immunofluorescence (Figure 1 A; Figure 3 A). Cells were regularly tested negative for mycoplasma contamination using Universal Mycoplasma Detection Kit (ATCC).

### Confocal microscopy

Images were acquired using a confocal laser scanning microscope (CLSM, FluoView FV4000; Evident, Tokyo, Japan) equipped with a water immersion objective (UPLSAPO60XW, 60x, NA = 1.2). All images were processed using ImageJ/FIJI (Schindelin et al., 2012).

### Immunostaining

For Immunofluorescence (IF) analysis, 2.0×10^5^ cells (WT and NM2B-KO) or 2.5×10^5^ cells (γ-actin-KO) were seeded in the inner ring of a µ-dish 35 mm (high, glass bottom). For the mixed cultures of WT/γ-actin-KO and WT/NM2B-KO, the cell density of each cell line was halved and then combined. Cells were grown to confluency for 48 h, washed twice with PBS containing Ca^2+^ and Mg^2+^ (PBS^++^), and fixed with 1% paraformaldehyde (PFA) for 30 min at room temperature. Cells were then treated with pre-cooled methanol (MeOH) for 7 min at −20°C. Unless otherwise noted, each subsequent incubation step was followed by washing three times with PBS^−−^. Next, the cells were permeabilized with Triton X-100 (0.1% (*v*/*v*) in PBS^−−^) for 10 min at room temperature. Then, goat serum blocking/dilution buffer (2% (*v*/*v*) normal goat serum in PBS^−−^) was added for 30 min at room temperature. Primary antibodies (5 µg mL^− 1^, Table S1), prepared in the same buffer, were added directly without additional washing step and incubated with the samples overnight at 4°C. The next day, the samples were brought back to room temperature. Washing steps from this point forward were performed for five minutes each on a shaker. Fluorescently labeled secondary antibodies (5 µg mL^−1^, Table S1) were then added for 3 h.

For F-actin staining, the medium was aspirated and cells were fixed using 4% PFA for 20 min, followed by permeabilization with 0.1% (*v*/*v*) Triton X-100 in PBS^−−^ for 10 min. Samples were then incubated with Alexa Fluor™ 647-phalloidin (33 nM in BSA blocking/dilution buffer, 2% BSA (*w*/*v*) and 0.1% (*v*/*v*) TWEEN^®^ 20 in PBS^−−^) for 45 min. Samples were washed three times with PBS^−−^ after each step.

Prior to imaging, the ZO-1 monoclonal antibody Alexa Fluor™ 488 (2.5 µg mL^−1^) was diluted in the same buffer used for the prior staining steps of the relevant sample, incubated with the samples at room temperature for 30 minutes, followed by washing three times for 5 min each on a shaker with PBS^−−^ and kept in the same buffer for imaging.

### Immunofluorescence analysis

To quantify the apical fluorescence intensity, multiple confocal z-stacks were recorded, and sum intensity projections were generated in ImageJ/FIJI, with the apical side of the monolayer identified via an orthogonal view and the ZO-1 signal. A custom Python (version 3.13, Python Software Foundation, Wilmington, DE, USA) script was employed to binarize the ZO-1 channel and used to define individual cell masks, excluding cells that were not completely within frame. The mean apical fluorescence intensity per cell was calculated within these masks. For each staining, single-cell values were normalized to the median fluorescence intensity of all WT cells of the respective staining, referred to as the relative fluorescence intensity (RFI).

### siRNA-mediated depletion of proteins

For siRNA-mediated depletion, 6.5×10^4^ WT cells or 8.5×10^4^ γ-actin-KO cells were seeded in the inner ring of a glass µ-dish 35 mm (high for CLSM and low for AFM). Twenty-four hours after seeding, the cells were transfected with Lipofectamine™ RNAiMAX in Opti-MEM™ medium containing 100 nM siRNA (Table S1). WT cells were transfected with siControl, siβ-actin, siγ-actin, or siNM2A, or with a combination of siβ-actin and siNM2A at 100 nM each. γ-actin-KO cells were transfected with siNM2A. For samples intended for atomic force microscopy (AFM), 100 nM BLOCK-iT™ Alexa Fluor™ Red Fluorescent Control was included during transfection to identify transfected cells. After six hours, the transfection medium was replaced with M10F⁻. Three days after transfection, the cells were either fixed and stained as described above for CLSM imaging or measured live by AFM.

### Atomic Force Microscopy (AFM)-based indentation measurements

Indentation relaxation measurements were carried out using either a NanoWizard3 or NanoWizard4 (JPK Instruments, Berlin, Germany) mounted on an inverted microscope (IX 81; Olympus, Tokyo, Japan). Silicon nitride cantilevers featuring a sharp tip and a nominal spring constant of 0.01 N m^−1^ (MLCT C, Bruker AFM Probes) were used. The deflection sensitivity of each cantilever was determined from force curves recorded on the glass bottom of a μ-dish (low) filled with M10F⁻ containing 15 mM HEPES and 0.1 mg mL^−1^ Penicillin/Streptomycin, referred to as M10F^+^. The individual spring constant was obtained by the thermal noise method (Hutter and Bechhoefer, 1993). Cells were seeded in the inner ring of µ-dishes 35 mm (low, ibiTreat), using 2.0×10^5^ cells per dish for WT and NM2B-KO, and 2.5×10^5^ cells for γ-actin-KO. To measure the viscoelastic properties of the central apical cell cortex, the confluent cell monolayer was washed three times with M10F⁻. Then, either 1.5 mL of M10F⁺ was added, or 1.5 mL of M10F⁺ containing either *para*-aminoblebbistatin (Bleb, 50 μM) or latrunculin A (LatA, 1 μM) was added to the samples for actomyosin perturbation. Inhibitor treated samples were incubated in a humidified incubator at 37°C and 5% CO₂ for 15 minutes prior to measurement. Next, the samples were mounted on the AFM stage, and the temperature was maintained at 37°C using a Petri dish heater (JPK Instruments, Berlin, Germany). Indentation was performed at a constant speed of 2 μm s^−1^ until a maximum force of 1 nN was reached. At this point, the feedback was switched to a constant distance, and the force relaxation was monitored over time. After a dwell time of 0.5 s at constant height, the cantilever was retracted at the same speed. Five consecutive force curves were recorded at the apical center of individual cells within the monolayer using the same indentation parameters.

Each force relaxation curve was fitted using a custom written Python (version 3.13) script. All fits were visually inspected by overlaying the fitted curve on the experimental data. Curves that could not be properly described by the model were discarded. Each retained curve resulted in its own set of contractile pre-stress *T*_0_, area compressibility modulus 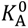, and fluidity *β* values. These values were averaged separately for each cell over all the retained curves recorded from that cell. Thus, every cell was represented by one value per parameter.

For siRNA-transfected samples, transfected cells were briefly identified by their BLOCK-iT™ Alexa Fluor™ Red Fluorescent Control signal prior to indentation using an X-Cite 120PC Q fluorescence lamp (Excelitas Technologies, Waltham, MA, USA), which was switched off during the actual measurements. Only cells with a notable fluorescence signal were selected. Then, cells were localized in the brightfield channel to position the cantilever over the cell center. The correlation between the BLOCK-iT™ Alexa Fluor™ Red Fluorescent Control signal and target protein depletion is shown for siβ-actin-treated samples in *Figure S3*. All remaining procedures and analyses were performed as described earlier.

### Substrate and culture duration control

To evaluate the impact of growth substrates and prolonged culture, 6.5×10^4^ WT cells were seeded on glass µ-dishes (low) and tissue culture plastic µ-dishes (low, ibiTreat) in the inner ring of the respective dish. The cells were grown to confluency for 96 hours without transfection and measured by AFM as described above.

### Viscoelasticity assessment

The model used to fit the experimental force relaxation data is based on the central assumption that the plasma membrane/cortex shell resists deformation solely through tension *T*, which consists of the pre-stress *T*_0_ of the contractile actomyosin cortex, and the area compressibility modulus multiplied by the relative area dilatation *K*_A_*α*:

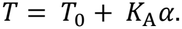

*T*_0_ denotes the time-invariant pre-stress of the membrane/cortex shell, while the area compressibility modulus *K*_A_ reflects the elastic resistance to area strain. We assume that the viscoelasticity of *K*_A_ obeys a power law 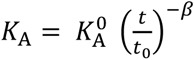 with 0 ≤ *β* ≤ 1 and *t*_0_ = 1 *s* (set arbitrarily). Applying the elastic-viscoelastic-correspondence principle leads to the following equation:

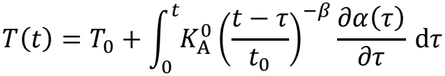

The cell’s shape is approximated as a spherical cap, which is parameterized by its base radius and contact angle. Using this geometry as the starting point, the minimal surface is computed for a series of indentation depths to obtain the force response, as previously described (Hubrich et al., 2020).

Membrane tension *T*_t_ was calculated from tether rupture forces *F*_t_ at the end of the retraction curve via 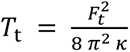 with the bending modulus *κ* = 2.7 × 10^−19^ J. (Dai and Sheetz, 1999; Brochard-Wyart et al., 2006; Pietuch et al., 2013) Analysis was performed using the JPK SPM Data Processing Software (ver. 8, JPK Instruments).

### Quantification and statistical analysis

Data processing, statistical analysis, and visualization were all carried out using Python (version 3.13). Throughout this study, biological replicates *N* denote independent seedings prepared on separate days, technical replicates *m* the total number of samples measured across these seedings, and *n* the total number of cells analyzed. All measurements were obtained from at least two independent seedings.

Statistical significance was assessed using either a hierarchical bootstrap test or a two-sided Mann-Whitney U test. A *p*-value below 0.05 was considered significant, denoted by one asterisk (*), and indicated by two (**) or three (***) asterisks for *p* < 0.01 and *p* < 0.001, respectively. Comparisons with *p* ≥ 0.05 were considered non-significant and are not indicated in the figures. The applied test as well as the exact *p*-values are provided in the respective figure caption.

Several samples originated from the same seeding, and multiple cells were analyzed from each sample. Measurements within the same seeding are not independent. Treating every cell or curve as an independent observation underestimates the variance and inflates the false-positive rate of conventional tests, whereas averaging down to one value per seeding leaves only a few values per condition and strongly reduces statistical power. The hierarchical bootstrap keeps the false-positive rate at the nominal level while retaining more power than such summarizing (Saravanan et al., 2020). Therefore, the data were hierarchically structured. Measurements from the same seeding were grouped together for analysis. Statistical significance was assessed using a hierarchical bootstrap with 10,000 iterations. In each iteration, seedings were resampled with replacement within each condition. Then, cells were resampled with replacement within each selected seeding (Davison and Hinkley, 1997). Individual curves were not resampled, because each cell was represented by the mean over its curves, whose scatter already contains the curve-to-curve variability. The condition statistic was calculated as the unweighted mean of the per-seeding means so that each seeding carries equal weight irrespective of its number of cells. Pairwise differences between conditions were computed for each iteration, and two-sided *p*-values were obtained as twice the proportion of bootstrap differences that fell on the opposite side of zero from the observed difference. The 95% confidence interval was defined by the 2.5th and 97.5th percentiles of the bootstrap difference distribution. Comparisons for which no bootstrap difference crossed zero were reported as *p* < 0.0002. Not all possible pairwise comparisons were computed. Only the clonal cell lines had their apical fluorescence intensity quantified. For each staining, the respective knockout was compared to the WT. For the AFM data, each mutant cell line was compared to the WT, and each pharmacological treatment (Bleb and LatA) was compared to the same cell line’s untreated control.

The membrane tension *T*_t_ determined from tether rupture events and the AFM parameters of the substrate controls were compared using a two-sided Mann-Whitney U test. For each condition, all values were pooled without averaging per cell or seeding, so that each rupture event and each cell, respectively, was treated as an independent observation. For the tether data, each mutant cell line was compared to WT. For the substrate controls, WT cells grown on glass were compared to WT cells grown on plastic.

### AI use

During manuscript preparation, the authors used Claude (Anthropic; Claude Opus 5.5) to review the text for consistency and language. The authors take full responsibility for the content.

### Online supplemental material

Fig. S1 shows the apical mean RFI per cell as a function of cell area for all stainings and cell lines. Fig. S2 shows representative AFM force curves with the model fit and with tether rupture events, and the apical membrane tension determined from membrane tethers. Fig. S3 shows how siRNA-transfected cells were identified with the fluorescent transfection indicator. Fig. S4 shows the mechanical parameters of untransfected cells on glass and tissue culture plastic after prolonged culture. Fig. S5 compares WT and γ-actin-KO cells under siControl conditions. Table S1 lists the antibodies and siRNA sequences used in this study.

## Data Availability Statement

### Data

The data supporting the findings of this study are available within the article and its online supplemental material. Raw AFM force curves and confocal image stacks are available from the corresponding author upon reasonable request.

### Software

The custom code for the viscoelastic analysis of force curves, the quantification of apical fluorescence intensity and the hierarchical bootstrap is available from the corresponding author upon reasonable request.

## Acknowledgments

Funding by the Deutsche Forschungsgemeinschaft (DFG, German Research Foundation) through project-ID 449750155, RTG 2756, project B1 (to A. Janshoff) is gratefully acknowledged. The authors thank Burkhard Geil for helpful discussions on image analysis and Angela Rübeling for her expert assistance with the cell culture.

## Supplemental material

**Figure S1.**
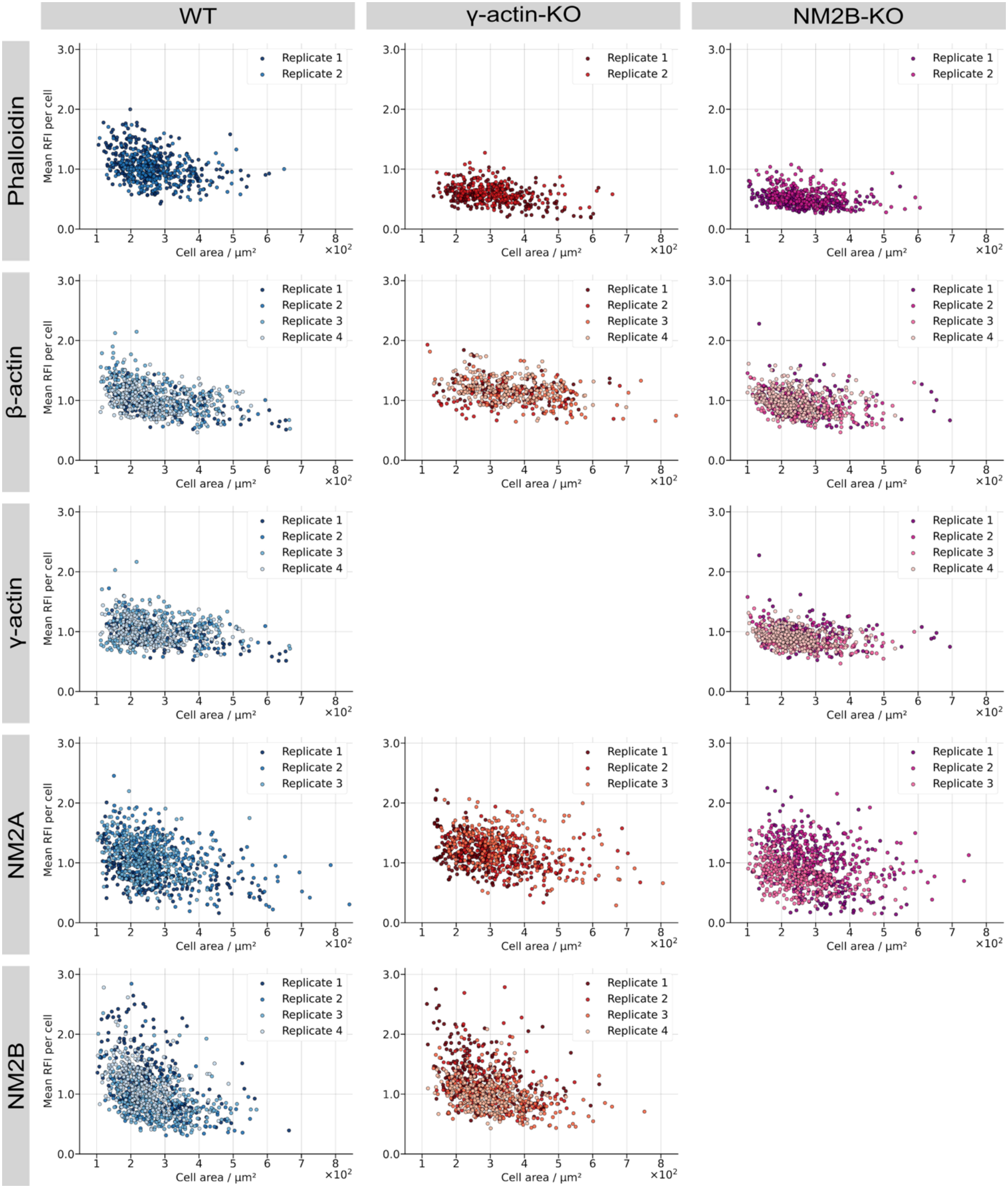
Apical mean relative fluorescence intensity (RFI) per cell as a function of cell area across cell lines and staining. The apical mean relative fluorescence intensity (RFI) per cell plotted against the corresponding cell area for phalloidin-labeled F-actin, β-actin, γ-actin, non-muscle myosin 2A (NM2A), and non-muscle myosin 2B (NM2B) from top to bottom. Data were collected for wild-type (WT), γ-actin-knockout (γ-actin-KO), and non-muscle myosin 2B-knockout (NM2B-KO) MDCK II cells from left to right. For each staining, values were normalized to the overall respective WT median. Each dot in the graph represents an individual cell, and the use of different shades of a particular color serves to distinguish between the technical replicates. Data for phalloidin was obtained from *N* = 2 and *m* = 2 (WT: *n* = 551, γ-actin-KO: *n* = 446, NM2B-KO: *n* = 549), β-actin from *N* = 3 and *m* = 4 (WT: *n* = 676, γ-actin-KO: *n* = 511, NM2B-KO: *n* = 752), γ-actin from *N* = 3 and *m* = 4 (WT: *n* = 676, NM2B-KO: *n* = 752), NM2A from *N* = 3 and *m* = 3 (WT: *n* = 856, γ-actin-KO: *n* = 748, NM2B-KO: *n* = 841), and NM2B from *N* = 3 and *m* = 4 (WT: *n* = 999, γ-actin-KO: *n* = 866). Throughout, *N* = number of biological replicates, *m* = total number of technical replicates and *n* = total number of cells.

**Figure S2.**
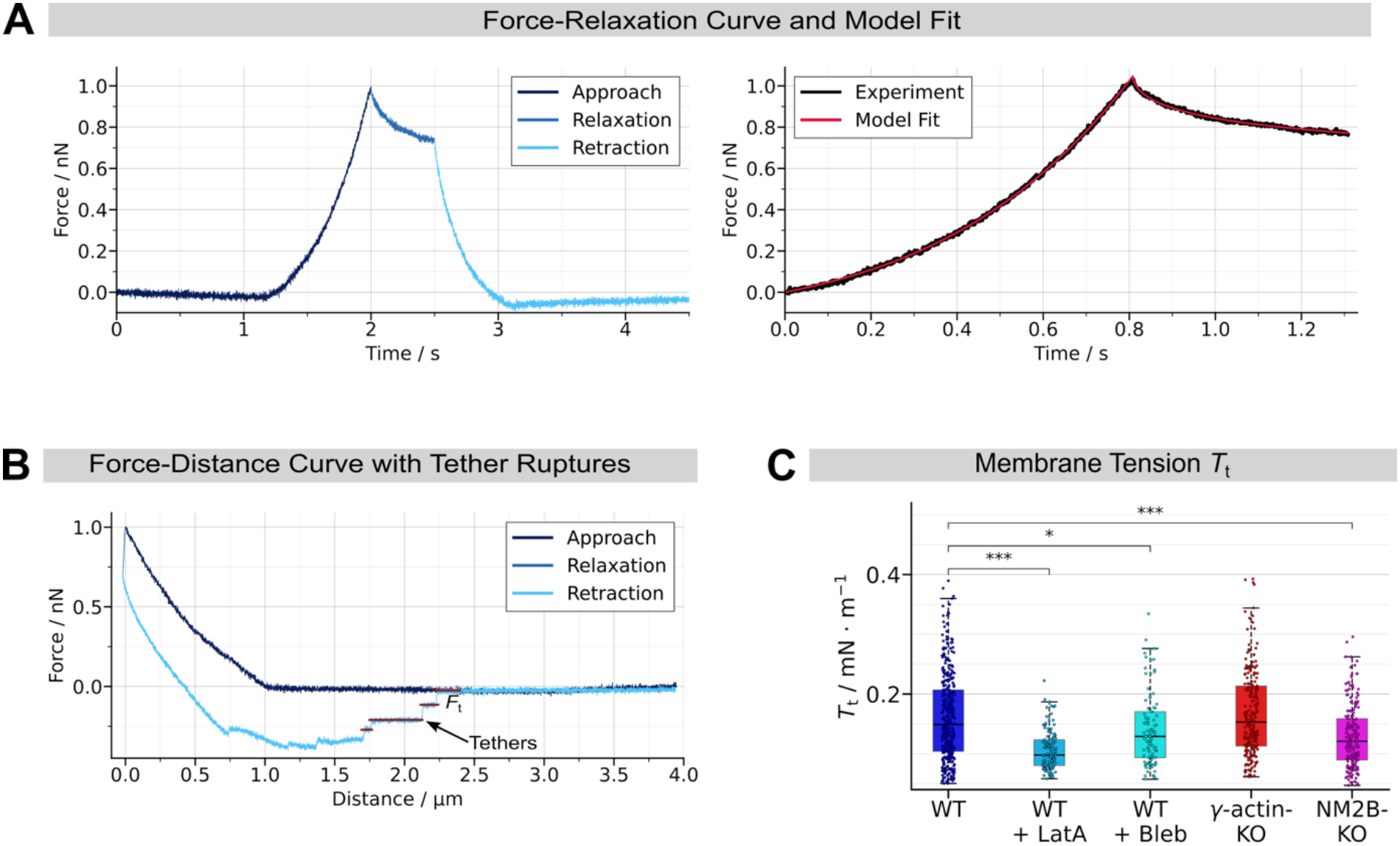
Typical force curves of AFM indentation experiments on MDCK II cells and apical membrane tension determined from membrane tethers. A Force-relaxation curve. Left: Force as a function of time, showing the approach (dark blue), relaxation (blue), and retraction (light blue) segments. Right: Experimental data (black) and model fit (red) from the contact point to 0.5 s of the relaxation segment. B Force-distance curve with tethers pulled during the retraction (light blue) of the cantilever from the cell surface. Tethers appear as force plateaus (red line, arrow) followed by a vertical increase in force. The height of the plateau corresponds to the tether force *F_t_*. The distance on the x-axis is given relative to the point of maximum indentation. C Membrane tension *T_t_* of the apical cell surface comparing wild-type (WT) (blue, *N* = 3, *m* = 7, *n* = 171 cells, 374 tethers), WT cells treated with latrunculin A (LatA) (deep sky blue, *N* = 3, *m* = 6, *n* = 101 cells, 125 tethers) or *para*-aminoblebbistatin (Bleb) (cyan, *N* = 2, *m* = 4, *n* = 79 cells, 100 tethers), γ-actin-knockout (γ-actin-KO) (red, *N* = 4, *m* = 8, *n* = 151 cells, 226 tethers), and non-muscle myosin 2B-knockout (NM2B-KO) (magenta, *N* = 5, *m* = 8, *n* = 131 cells, 185 tethers) MDCK II cells. In comparison to WT, LatA treatment (*p* < 0.0001), Bleb treatment (*p* = 0.0238) and NM2B-KO (*p* < 0.0001) display a decrease in *T_t_*, whereas *T_t_* of γ-actin-KO cells remains unchanged (*p* = 0.1462). Boxes show median and interquartile range, and whiskers extend to 1.5 times the interquartile range. Dots represent individual tether rupture events. Indicated significance levels were obtained from a two-sided Mann–Whitney U test, with each tether treated as an independent observation: *** *p* < 0.001, ** *p* < 0.01, * *p* < 0.05. Throughout, *N* = number of biological replicates, *m* = total number of technical replicates, *n* = total number of cells.

**Figure S3.**
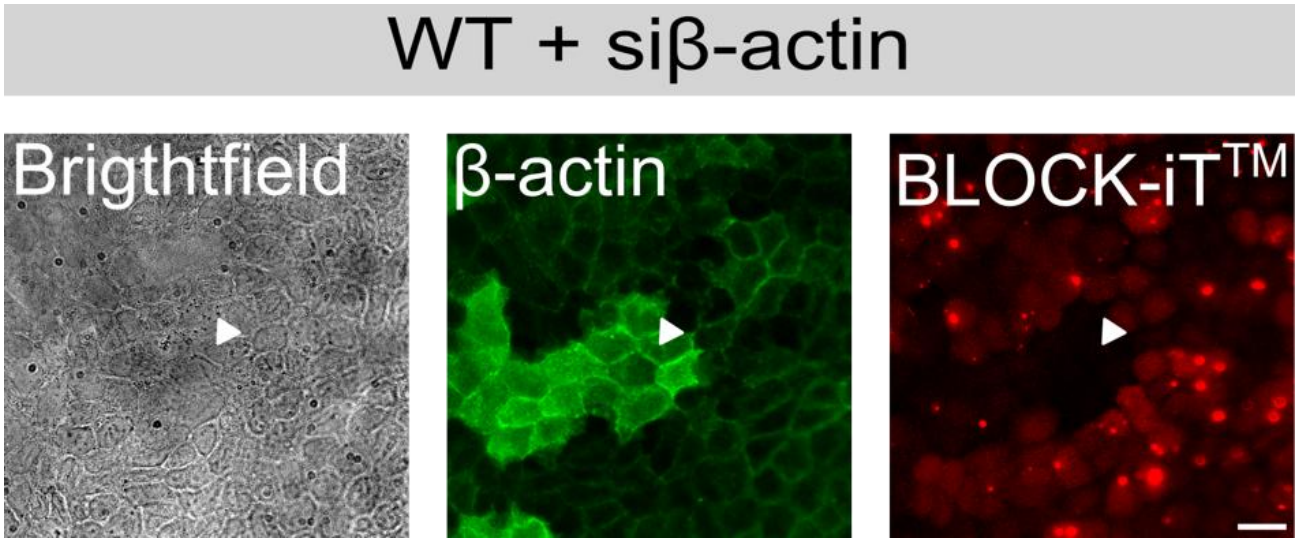
Identification of siRNA-transfected MDCK II cells for AFM measurements using a fluorescent transfection indicator. Brightfield (left), β-actin (center, green), and BLOCK-iT™ Alexa Fluor Red Fluorescent Control (right, red) images of fixed wild-type (WT) MDCK II cells subjected to siRNA-mediated depletion of β-actin. Transfected cells show a pronounced BLOCK-iT™ signal with reduced β-actin fluorescence labeling, while non-transfected cells maintain normal levels of β-actin labeling and emit negligible BLOCK-iT™ signal. Arrowheads point to the same non-transfected cells in all three channels. AFM measurements of transfected cells were performed exclusively on cells with a high BLOCK-iT™ signal, identified in the fluorescence channel prior to indentation. The brightfield channel was used to confirm cell identity and to position the cantilever over the cell center. Scale bar = 20 µm.

**Figure S4.**
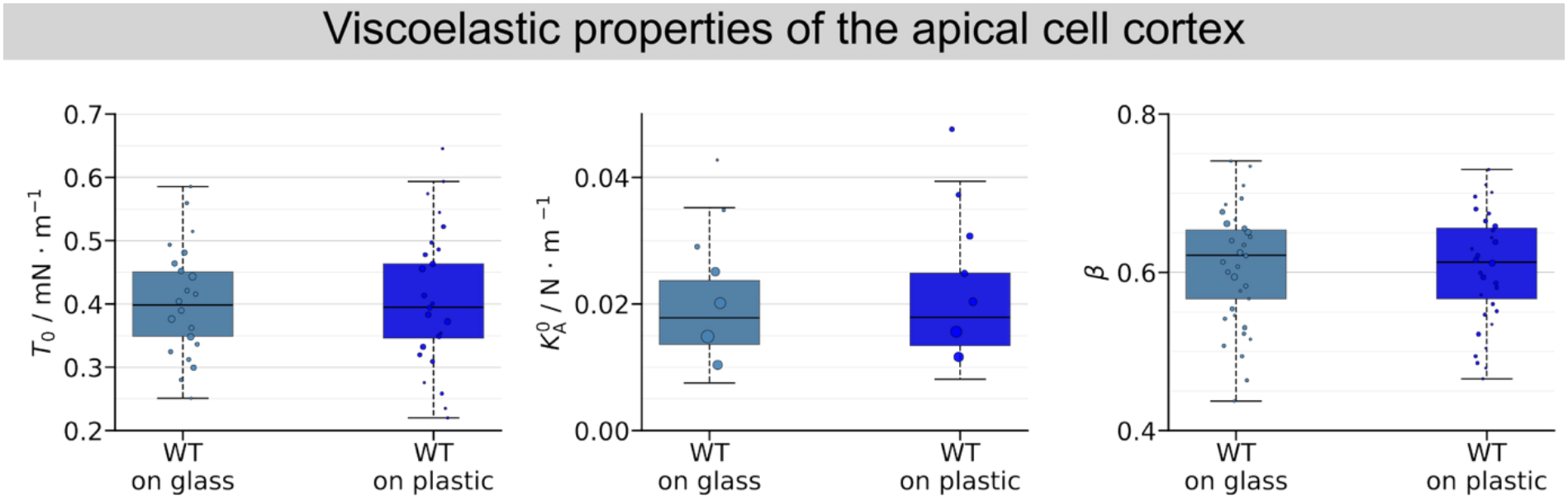
The mechanics of the apical cortex are comparable on glass and tissue culture plastic. Prolonged culture increases fluidity and decreases the area compressibility modulus. Contractile pre-stress *T*_0_ (left), area compressibility modulus 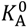 (center), and fluidity *β* (right) of the central apical cell cortex, measured by atomic force microscopy (AFM) nanoindentation, comparing untransfected wild-type (WT) MDCK II cells grown on glass (steel blue, *N* = 2, *m* = 2, *n* = 81) or on plastic (blue, *N* = 2, *m* = 2, *n* = 67) cultured for 96 h. WT cells on glass and on plastic show no significant differences in *T*_0_ (*p* = 0.7874), 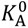 (*p* = 0.5662), and *β* (*p* = 0.7609). After 96 hours, *β* exceeds 0.6 in untransfected WT cells, compared to a median of 0.51 after 48 hours (Figure 1 D). This identifies culture duration, rather than the transfection procedure, as the origin of the elevated fluidity in the siRNA experiments (Figure 2 D). Boxes show the median and interquartile range, and whiskers extend to 1.5 times the interquartile range. Dots represent binned single-cell measurements, with marker area scaled to the number of cells per bin. Indicated significance levels were obtained from a two-sided Mann–Whitney U test, with each cell treated as an independent observation: *** *p* < 0.001, ** *p* < 0.01, * *p* < 0.05. Throughout, *N* = number of biological replicates, *m* = total number of technical replicates and *n* = total number of cells.

**Figure S5.**
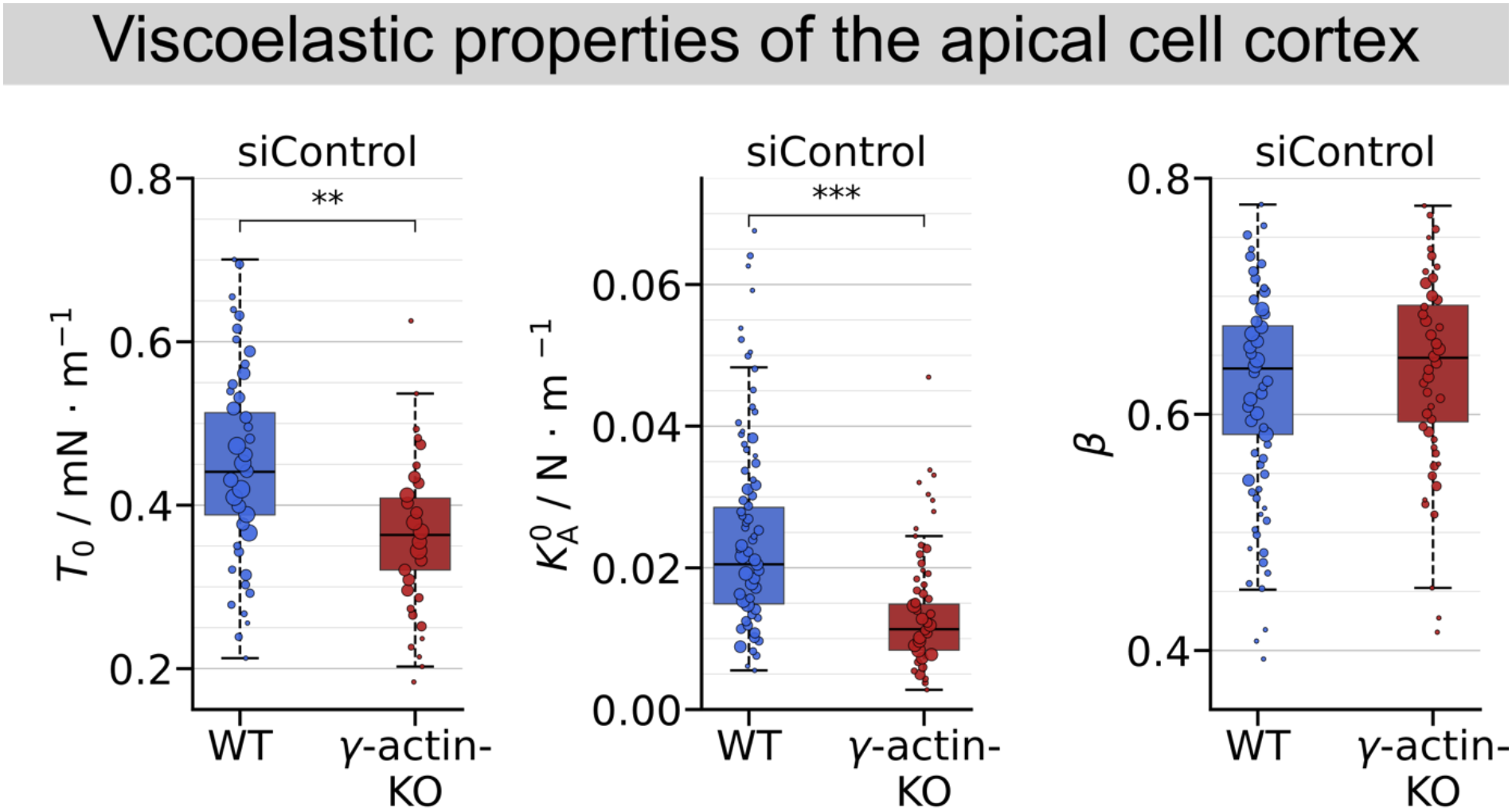
γ-actin-KO MDCK II cells maintain reduced apical contractile pre-stress *T*_0_ and stiffness *K*_A_^0^ under siControl treatment. Contractile pre-stress *T*_0_ (left), area compressibility modulus 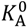 (middle), and fluidity *β* (right) of the central apical cell cortex, measured by atomic force microscopy (AFM) nanoindentation, comparing wild-type (WT) (royal blue, *N* = 4, *m* = 6, *n* = 272) and γ-actin-knockout (γ-actin-KO) (dark red, *N* = 4, *m* = 5, *n* = 169) MDCK II cells subjected to siControl treatment. In comparison to WT, γ-actin-KO cells display a decrease in *T*_0_ (*p* = 0.0012) and 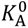 (*p* < 0.0002), whereas *β* remains unchanged (*p* = 0.5286). Boxes show median and interquartile range, and whiskers extend to 1.5 times the interquartile range. Dots represent binned single-cell measurements, with marker area scaled to the number of cells per bin. Indicated significance levels were obtained from a hierarchical bootstrap test: *** *p* < 0.001, ** *p < 0.01,* * *p < 0.05*. Throughout, *N* = number of biological replicates, *m* = total number of technical replicates and *n* = total number of cells.

